# Topological characterization of combinatorial fitness landscapes using merge trees

**DOI:** 10.64898/2026.12.01.770416

**Authors:** Igors Dubanevics, Ondřej Draganov, Amedeo Roberto Esposito, Fyodor A. Kondrashov

## Abstract

The fitness landscape was introduced as an abstraction to understand fundamental aspects of evolution on a genetic level. At its core, a fitness landscape is a dimensionality reduction for a highly dimensional genotype or sequence space into three dimensions. The utility of such dimensionality reduction is that human intuition can be easily applied to the low-dimensional representations, facilitating the theory of genotype evolution in the context of the genotype-to-fitness mapping. Fitness landscapes are also used as a tool in protein design and engineering, which require the same solution of the genotype-to-fitness or sequence-to-function problem. However, data shows that such extreme dimensionality reduction from a fully combinatorial sequence space to just a few dimensions does not capture biological reality, preventing accurate modeling of the sequence-to-functional relationship. Tools are therefore needed that reduce the dimensionality of sequence space without sacrificing biological information. Here, we develop the open-source Topographer package, which integrates merge trees and persistent homology mathematical approaches from topological data analysis with statistical and biological parameters of the empirical dataset. We reasoned that a tree representation of the fitness landscape may also be amenable to human intuition with minimal sacrifice of the underlying dimensional complexity. We showcase the power of this approach by using this tool to understand the largest available combinatorial fitness landscape of about 262,000 genotypes. We show that the dimensionality reduction through merge trees, coupled with statistically- and biologically-aware analyses, results in a different and simpler landscape than was reported previously for the same data. These results demonstrate the utility of merge trees in depicting fitness landscapes in an interpretable manner without sacrificing the underlying dimensionality of the landscape, with immediate application in molecular evolution and protein design.

**Author summary:** The fitness landscape is one of the most useful abstractions in evolutionary biology. It simplifies a highly dimensional sequence-to-function relationship into a landscape-like three-dimensional structure that is amenable to human understanding. However, real fitness landscape data cannot always undergo such dimensionality reduction without a substantial loss of information and biological meaning. In this work, we present a tool that implements topological data analysis for combinatorial fitness landscapes. We apply this tool to the largest available combinatorial fitness landscape dataset, obtaining a simplified and biologically meaningful representation. The implemented topological analysis can be widely applied to empirical datasets, resulting in more faithful dimensionality reductions of fitness landscapes and improved accuracy of their biological interpretation.

## Introduction

The concept of the fitness landscape has a central role for understanding evolution [9–14] and is utilized in protein bioengineering [1–8]. The fitness landscape is the representation of the fitness values of all possible genotypes in a predefined sequence space. For example, a gene 300 nucleotides in length has a sequence space of 4^300^ possibilities. The fitness landscape of this gene has 301 dimensions, 300 of them representing individual sites of the gene, with an additional dimension given by the fitness value of each genotype. The original depiction of the fitness landscape by S. Wright conceded the challenges to imagine such highly-dimensional spaces [15] proposing to think intuitively about the relationship of genotypes and fitness as a three-dimensional object, in which one dimension represents fitness, while the multitude of all other genotype dimensions are collapsed into two. The resulting three-dimensional manifold object is akin to natural landscapes with mountain peaks, ridges and valleys. Evolution on a fitness landscape is analogous to a mountaineer traversing a mountain range walking along high mountain ridges. The main difference between this intuitive description and geographical landscapes is that fitness landscapes are not continuous surfaces, but rather complicated combinatorial objects.

However, experimentally assayed fitness landscapes of different genes and biological systems show that they often do not fit into the Procrustean spread of just three dimensions. Indeed fitness landscapes are multidimensional objects, defined by complex epistatic interactions between different nucleotide states at different sites [12,16–21].

Characterizing or visualizing these multidimensional objects is an unresolved and important challenge [22–24] because intuition built on low-dimensional objects cannot always be applied to higher-dimensional ones [22,25,26].

The availability of experimental data on fitness landscapes spurred a number of different ways to describe them. However, there is no clear consensus on how to do that in the context of the multidimensional nature of fitness landscape data [8,21]., The basal data of an empirical fitness landscape is just a measured fitness value for each genotype.

However, since human intuition struggles to visualize this data in a multidimensional representation, researchers often describe fitness landscapes by listing general properties of the landscape itself or the underlying biological rules. Such descriptions of fitness landscapes [14] generally fall into four categories. First, those that describe the overall “shape” of the landscape itself, such as the holey fitness landscape, shapes of the mountain-like fitness peaks or networks [9,16,25,27–30]. Second, those that describe properties of the fitness landscapes, such as ruggedness [31–35], the number of fitness peaks on the landscape [36,37], mutational robustness [38,39] or evolutionary path accessibility [40–45]. Third, studies that focus on the description of the nature of epistatic interactions in the landscape [5,16,17,46–49], which define its multidimensional nature. Finally, some authors focus on how structural or biophysical laws define the fitness landscape [50–58].

Here, we applied a method from topological analysis, called merge trees [59–63], which allowed us to characterize fitness peaks and their relation to each other in the same visual summary. We apply these methods to the largest available protein-coding combinatorial fitness landscape from [36], showcasing the utility of this approach for enhancing biological interpretation of such data. We further consider the representation of this dataset in light of the impact of experimental noise, and simple biological factors such as the presence of stop codons. Our analysis shows a more streamlined description of the fitness landscape data than the reported one [36] suggesting that applying merge trees to empirical fitness landscapes is a consistent method that can standardize description of empirical fitness landscape datasets and allow for direct comparison between different landscapes. An open-source Python package is made available with merge tree algorithms and other data analysis approaches for describing and analysing combinatorial fitness landscapes.

## Results

The essential problem with describing empirical fitness landscapes is that their underlying genotype space is inherently highly dimensional. A common way to describe the highly dimensional space of the fitness landscape, is to apply some dimensionality reduction and represent it as an object with fewer dimensions. Such a simplified fitness landscape may also have many dimensions, depending on the extent and nature of epistatic interactions, making its intuitively natural depiction a challenge. Because multidimensional spaces can be efficiently studied with merge trees [59,64] we applied them to combinatorial fitness landscape data to get insights into the underlying biology. Multidimensional fitness landscapes consist of peaks and ridges of high fitness and valleys and saddle points of low fitness between them. Merge trees is a technique that represents such multidimensional landscapes by collapsing points in space that belong to the same peak, ridge, or valley into a single branch of a tree. This approach may be particularly useful when applied to fitness landscapes because it effectively distinguishes between different fitness peaks and ridges on the landscape, the quality that most researchers consider.

To our knowledge, merge trees have not been applied to large-scale empirical fitness landscapes. Thus, we include a brief introduction to these methods and explain how they can be applied to real fitness data. Consider a combinatorial fitness landscape dataset where a fitness value was measured for all genotypes. Such a fitness landscape is a graph with each vertex representing one genotype—a sequence of nucleotides or amino acids—and an edge connecting two genotypes whenever they differ by a single substitution. Each vertex has an associated fitness value. A split tree, a type of merge tree constructed top-to-bottom, reveals peaks and ridges when the graph is scanned along the fitness dimension, from the highest fitness value to the lowest (**Fig 1**). As the threshold moves down the fitness axis, the split tree is created by the following recursive process. Scanning starts with the genotype with highest fitness. As the threshold lowers, the genotype with the second-highest fitness is either a different fitness peak, or a part of the same fitness ridge as the first, most fit genotype. If these two genotypes are connected by an edge, that is, they are mutational neighbors, they are merged into one branch of the split tree that represents a fitness ridge. Otherwise, a new branch is created. This process continues recursively, with each consecutive genotype integrated into a branch on the split tree if it is connected by an edge to any genotype that is already a member of that branch. When the landscape has more than one fitness ridge, the two top-down constructed branches will eventually merge at a saddle point, signifying the start of a new merged branch on the tree (**Fig 1**). When the lowest fitness value is reached, the resulting split tree is rooted at this global minimum and represents all fitness peaks and ridges of the landscape. A join tree is a bottom-up variant of merge trees that can be used to characterize fitness valleys. Join trees are constructed in exactly the same manner as split trees, except that the genotype graph is scanned from the bottom up, starting from the genotype with the lowest fitness.

**Fig 1.**
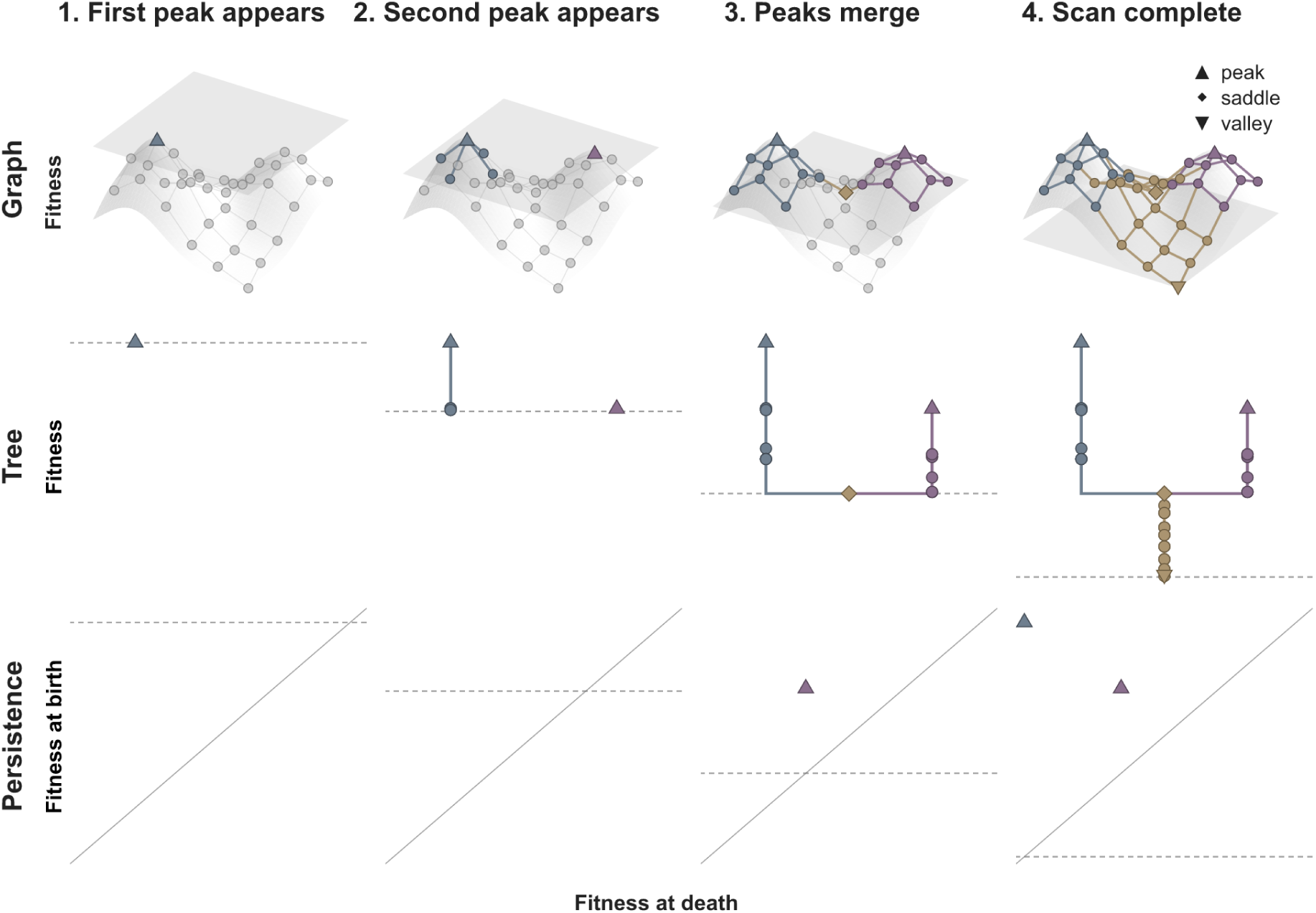
Split tree construction algorithm. A fitness landscape with two peaks (blue and purple triangles) separated by a saddle point (gold diamond) and a global minimum (gold down-triangle). As a descending threshold, represented by the plane, scans the landscape, spatial connectivity of everything above the plane is tracked and represented in a tree form. Each branch on the tree tracks a connected component, and two branches come together to continue as a new branch whenever the components merge. The resulting merge tree records ascending paths from each vertex to the peaks. Blue and purple vertices connect exclusively to their respective peaks, while gold vertices below the saddle point have paths to both. A persistence diagram with death of the branch on the horizontal axis and its birth on the vertical axis.

Persistent homology [65–67] quantifies the prominence of fitness peaks by tracking how connected regions of a fitness landscape appear and merge as the fitness threshold changes. The algorithm lowers the threshold from the global maximum, progressively including genotypes and the connected edges (**Fig 1**). A new peak is born whenever an added genotype has no connection to any previously included genotype. As the threshold decreases, these fitness ridges descending from the peaks grow until they meet at a saddle. When the two ridges merge, the fitness ridge associated with the lower peak dies while the ridge associated with the higher peak continues, following the Elder rule that decides which components survive a merge. The lower peak’s persistence is the difference between its highest fitness, the birth point, and the saddle’s fitness at death: a larger difference between birth and death indicates a more prominent peak with points farther away from the diagonal representing higher persistence. The extended construction also assigns finite pairings to features, such as the global peak, that survive the entire downward scan. Fitness valleys can be analyzed analogously by raising the threshold from the global minimum and tracking the appearance and merging of low-fitness regions.

We provide a computational package, the Topographer (**GitHub link:** https://github.com/oist/topographer), that implements several established algorithms of merge tree construction and downstream analyses for characterization of combinatorial fitness landscapes (**Fig 2**). The following tools are available in Topographer: *Merge tree construction*. Using sequence-fitness data as input, it creates split and join trees. *Persistent homology.* The persistence of the fitness peaks, the connected components stemming from a peak, is characterized by the fitness difference between the peak value (birth) and its saddle (death) with the Elder Rule ensuring that the earlier-birth leaf persists in the merge event. *Branch ordering*. The package can be used to calculate the Horton-Strahler order [68,69], which is commonly used in hydrology to define the structure of river systems. The Horton-Strahler order describes a normalized placement of each branch relative to its terminal and basal structure of the tree. *Biological properties of genotypes*. The package identifies which tree branches contain genotypes that differ from their closest saddle point only by a nonsense or synonymous change. *Positional entropy*. Topographer implements a calculation of the per-site entropy of DNA or protein sequences as the function of fitness.

**Fig 2.**
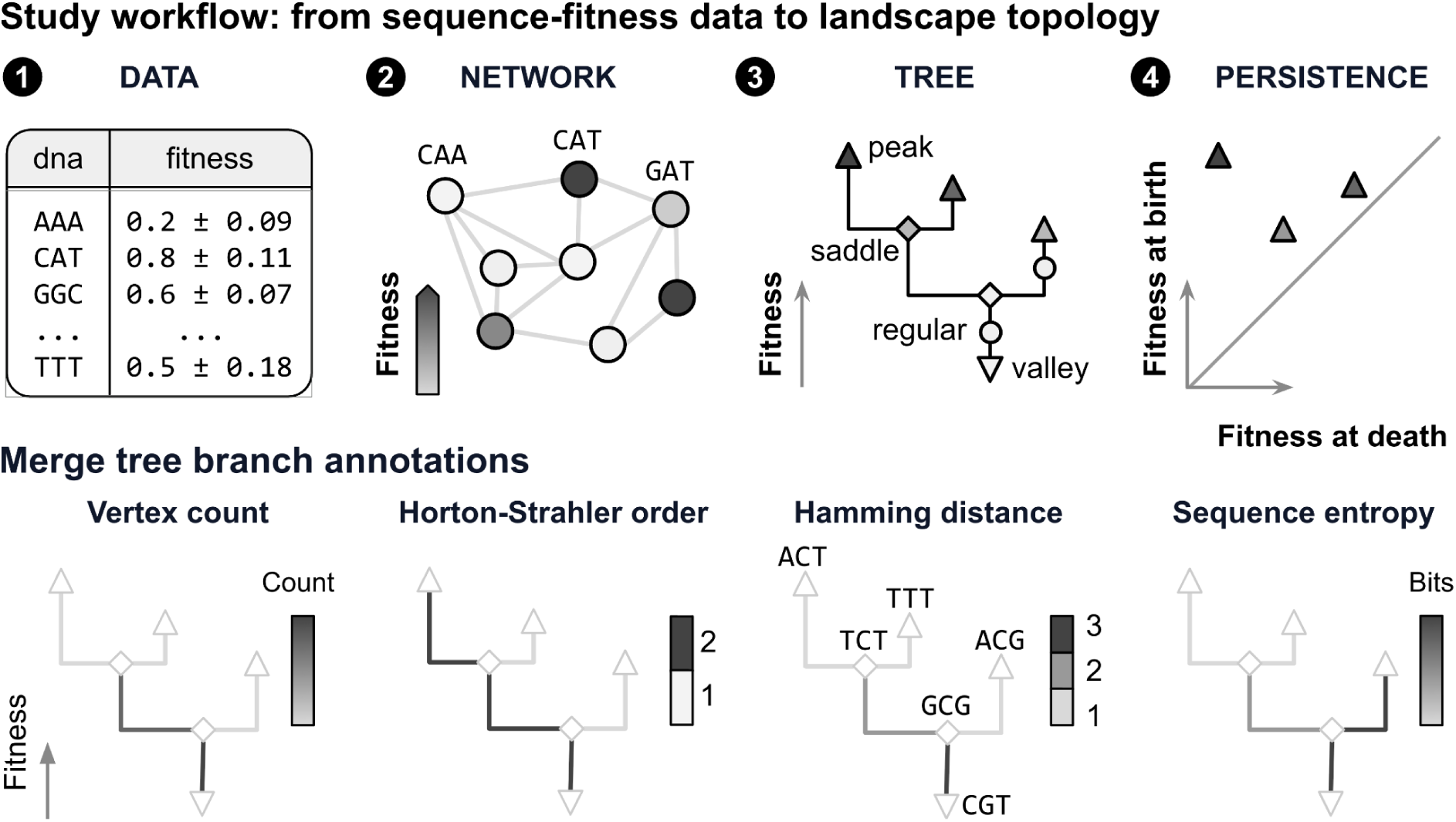
Our workflow of topological data analysis on a fitness landscape. Starting with sequence-fitness data a graph is constructed on which sequences are vertices and single mutational step neighbors are connected by an edge. Merge trees are then constructed, tracking pathways that monotonically change in fitness, and persistence of the tree branches is represented. The merge trees of the fitness landscape are annotated in different ways for a comprehensive description of the fitness landscape.

This approach can be used to determine which sequence states (nucleotide or amino acid) disproportionately contribute to high fitness levels. *Simplification*. Topographer implements a parametric fitness bootstrap on a fixed graph of experimental error rates to identify which peaks are not statistically significant and redefines the merge tree structure accordingly.

Merge trees may be a superior approach to visualize fitness landscapes because they provide a more faithful dimensionality reduction minimizing the disruption to the fitness ridge and peak integrity. Specifically, merge trees reconstruct fitness peaks in the global context of the entire landscape rather than relying only on the comparison of fitness values of neighboring sequences. They show all ascending fitness paths from any point in genotype space. We demonstrate the utility of merge tree description by applying the Topographer package to the largest available protein-coding combinatorial library [36]. These data consist of fitness values of ∼262,000 nucleotide sequences, comprising the (nearly) complete combinatorial set of 3 codons in the active site of the dihydrofolate reductase (DHFR) protein coded by the *folA* gene. Among the 9 nucleotide sites, the original study identified 514 fitness peaks—a surprisingly large number that led to the description of this landscape as an exceptionally rugged one. This description of the *folA* active site fitness landscape was considered in the context of how it changes our understanding of protein sequence evolution and evolvability [36].

We used the data from the genotypes as processed in [36]. Most of the measured genotypes had low fitness and did not contribute meaningfully to fitness ridges. Thus, Papkou et al. filtered out such lethal genotypes by fitting a Gaussian mixture to the fitness values and setting a threshold at the 0.999 quantile of the low-fitness (non-functional) component (μ = -0.721, σ = 0.069). This threshold corresponded to a fitness value of -0.508 with 750 of the 752 genotypes with two stop codons falling below it. Only 18,030 genotypes had fitness at or above the threshold, which were then used to construct a graph with each vertex representing a functional genotype and an edge connecting single mutational neighbors, where one of the connected genotypes was among the 18,030 fit genotypes. The largest connected component in the resulting graph was selected for further analysis, which contained 18,019 of the functional genotypes (**Table 1**) and 514 fitness peaks [36].

**Table 1.** Summary of the full, Papkou-filtered and Topographer-filtered graphs of the folA data. Fitness statistics describe all sequences present in each graph. Sequences with fitness greater than or equal to the corresponding threshold are classified as functional. Functional sequences of the Topographer-FDR graph must also pass the Benjamini–Yekutieli test at q = 0.05 (Methods). Functional percentages are given as relative to the number of sequences in that graph. The Topographer-FDR graph also contains 640 uncertain sequences (at or above the threshold but not passing the BY test), counted as neither functional nor non-functional. Dashes indicate quantities not defined for the full graph, which has no assigned functional threshold.

| **Metric** | **Full** | **Papkou** | **Topographer** | **Topographer-FDR (BY, q = 0.05)** |
|---|---|---|---|---|
| # of nodes | 261,333 | 135,178 | 102,575 | 98,131 |
| # of edges | 3,518,696 | 324,044 | 243,507 | 233,444 |
| Min fitness | -1.175 | -1.175 | -1.121 | -1.121 |
| Max fitness | 1.396 | 1.396 | 1.396 | 1.396 |
| Mean fitness | -0.654 | -0.585 | -0.546 | -0.538 |
| Median fitness | -0.714 | -0.702 | -0.697 | -0.696 |
| Threshold | — | -0.508 | -0.253 | -0.253 |
| # of functional sequences | — | 18,019 | 13,615 | 12,952 |
| # of non-functional sequences | — | 117,159 | 88,960 | 84,539 |
| % of functional sequences | — | 13.3% | 13.3% | 13.2% |
| Mean degree | 26.93 | 4.79 | 4.75 | 4.76 |

We applied the Topographer package to the same graph that was created using the -0.508 fitness threshold, obtaining a split tree with two branches (ridges) with an appreciable number (>100) of genotypes on the split tree (**Fig 3A**). Other peaks contained very few genotypes, with the majority of fitness peaks consisting of a single genotype protruding from the sea of lethal genotypes (**Fig 3B**). The Horton-Strahler order on the split tree, which classifies peaks (leaves on the tree) as having an order of 1, with branches leading up to the leaves an order of 2, and the order increasing with the depth of the tree branch, shows that the thick fitness ridge is also the deepest branch—trunk—of the split tree (**Fig 3C**).

**Fig 3.**
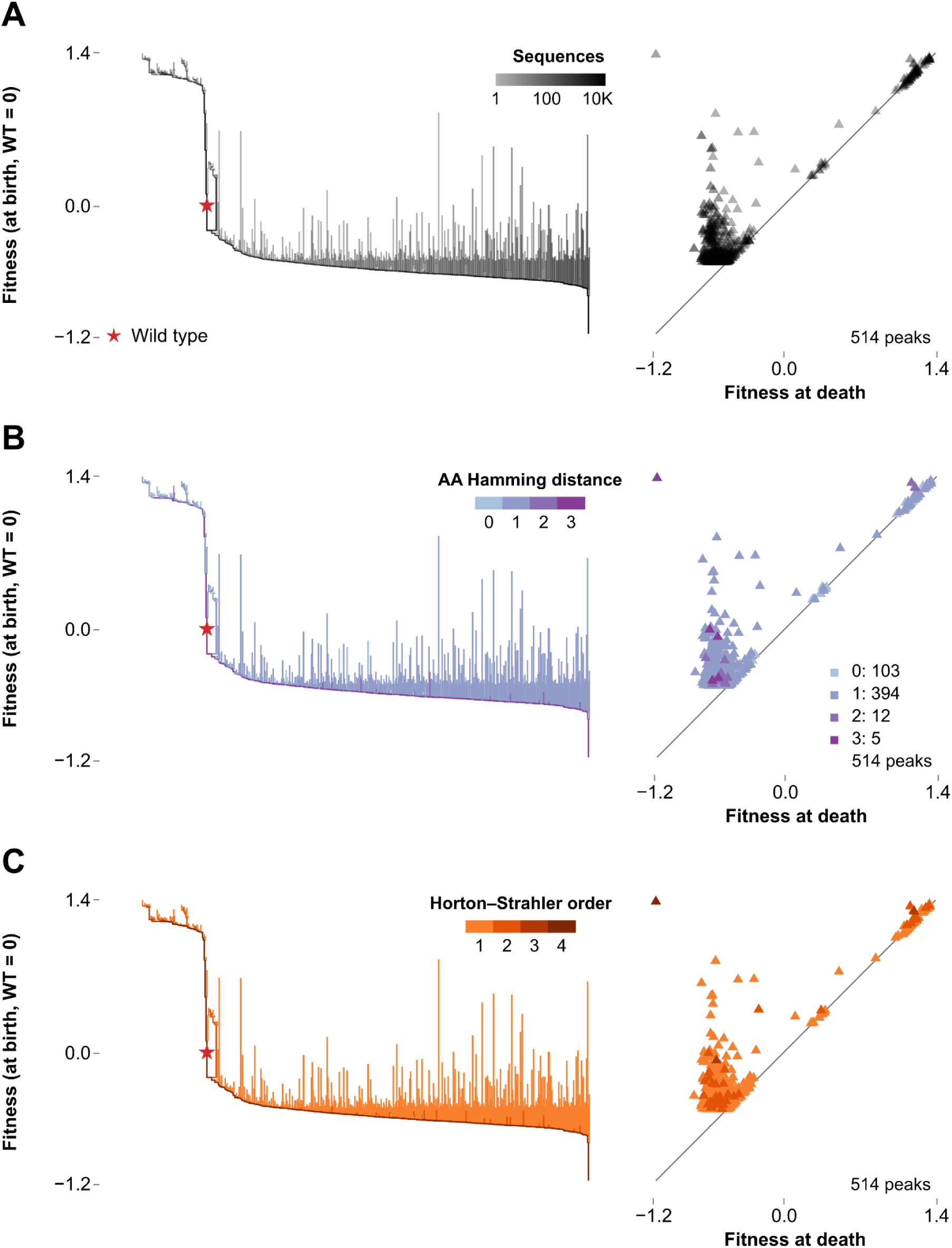
Analysis of the Papkou et al. (2023) graph. The split tree representation and persistent homology of the split tree representation of genotypes passing the -0.508 fitness threshold. The x-axis on the split trees is the algorithm’s best visual representation that does not have a defined meaning. The split tree branches merge separate connected components at saddle points. The colour schemas show the number of genotypes per branch (A), the amino-acid Hamming distance between the local fitness peak genotype and the nearest saddle point (B) and the Horton-Strahler order (C), each with a corresponding persistent diagram.

Many of the fitness peaks that are leaves on the tree with the Horton-Strahler order of 1, are also single genotype peaks (**Fig 3C**), meaning that there is only one genotype in the entire branch leading from the fitness peak until the nearest saddle point. Furthermore, many of these fitness peaks correspond to genotypes containing at least one stop codon (**Fig 4**). Some of these nonsense genotypes have relatively high fitness even though their direct neighbors have a fitness indistinguishable from lethality. We also considered the fitness peaks occupied by genotypes that differ from the nearest saddle points only by synonymous changes. We found that many of the small fitness peaks located on top of the two populated fitness ridges do not represent differences in amino acid sequence (**Fig 4**).

**Fig 4.**
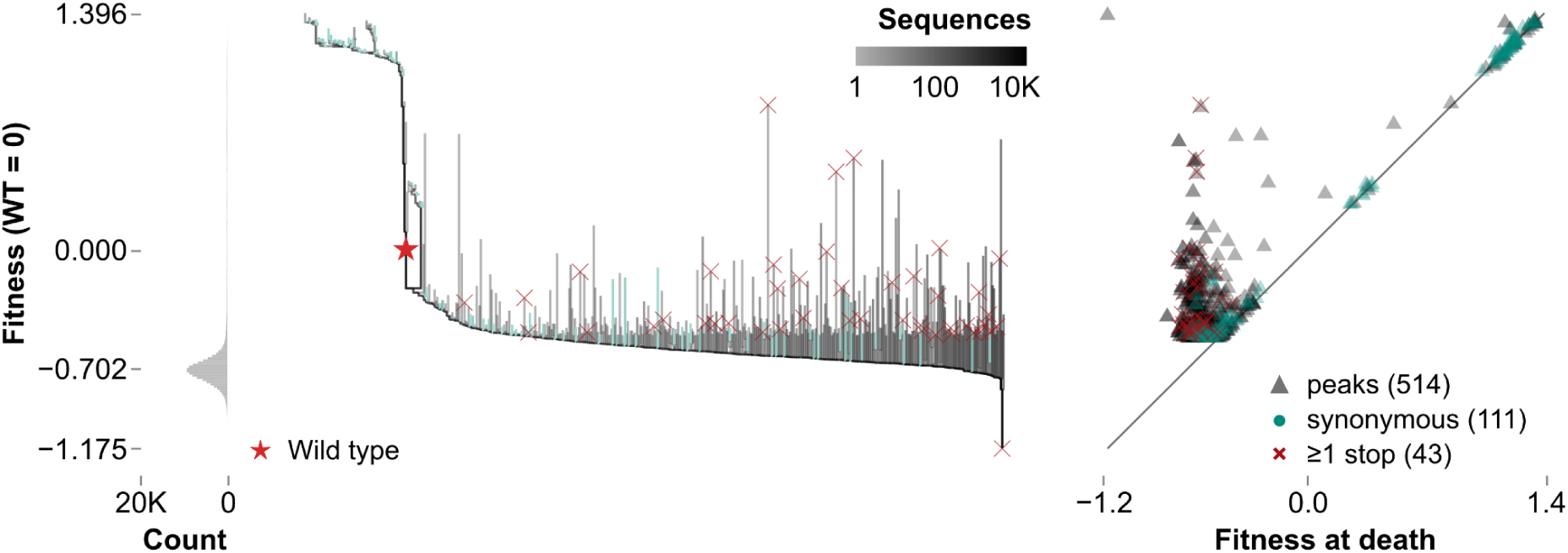
Stop codons and synonymous substitutions in Papkou et al. (2023) genotypes. The split tree representation and persistent homology of the split tree representation that include only genotypes with fitness ≥ -0.508. The respective colour schemas show fitness peaks with genotypes having one or more stop codons (red) or only synonymous differences (green) with the nearest saddle point.

To understand the full context of these isolated peaks, we examined the full, unfiltered graph containing all ∼262,000 measured genotypes (**Table 1**). The split tree representation of the raw unfiltered data of the *folA* active site fitness landscape reveals an interesting pattern. While the vast majority of genotypes had very low fitness and were located in the branch leading to the root of the tree. However, most fit genotypes, with fitness > -0.508, were part of a single fitness ridge leading up to the highest fitness peak of the landscape (**Fig 5**). Furthermore, the vast majority of the raw 4,055 fitness peaks on the graph were short, consisting of a single genotype protruding from a sea of low fitness, many of which encoded a stop codon (**Fig 5**). The persistence diagram of the full *folA* dataset merge trees demonstrated two key points. First, the fitness peaks along the main fitness ridge (see **Fig 3**) were also short (top-right corner of the persistence diagram in **Fig 5**).

**Fig 5.**
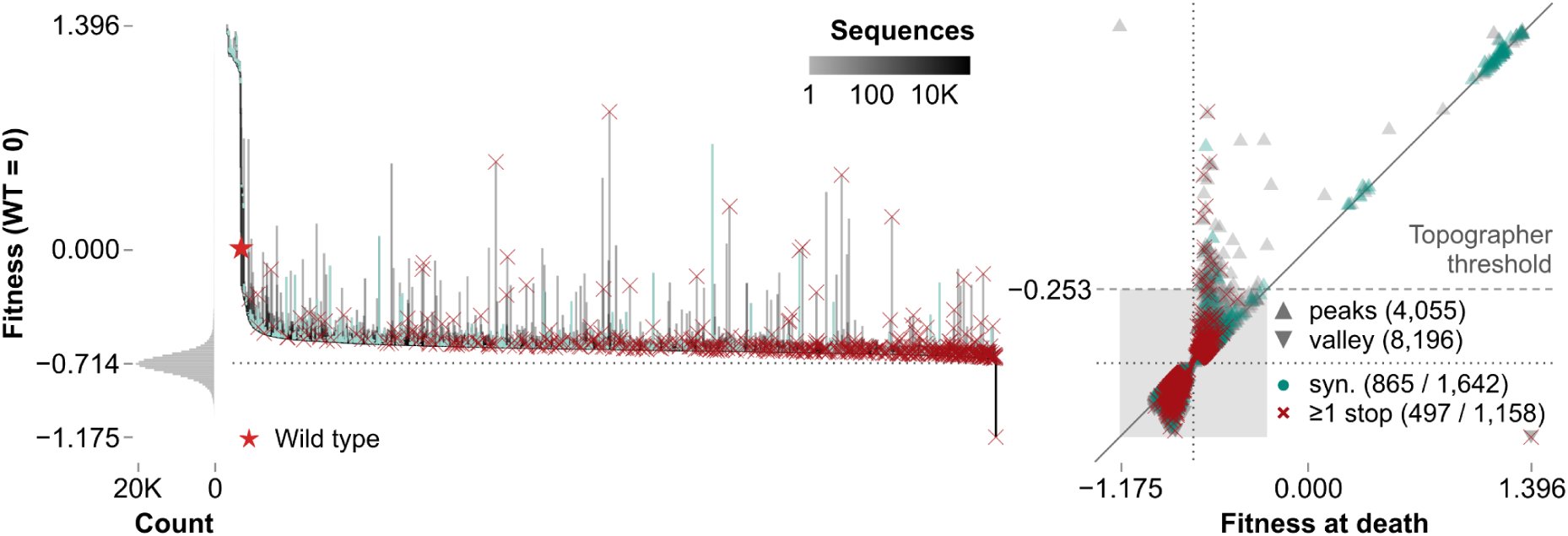
The merge trees and persistent homology of the raw DHFR (folA) fitness landscape data. A split tree with fitness (y-axis) represented relative to the wildtype sequence fitness of 0 and a histogram of the fitness of all sequences (left). A corresponding superimposed persistence diagram of the split and join trees show the fitness at which a fitness maximum or minimum first appears (y-axis) and the fitness values at which the maximum or minimum disappears (x-axis). Sequences at fitness maxima and minima that have at least one stop codon are shown in red. The dotted lines mark the median fitness across all measured sequences (horizontal on the tree; horizontal and vertical on the persistence diagram). The grey square is centered at the median birth/death value and delineates measurement noise and sets the functional threshold for the sequences. Noise is defined as symmetric around the point of lethality of -0.714 so all the birth-death pairs with fitness values lower than -0.253 were considered lethal.

Second, all fitness valleys converged at the same level of fitness (−0.714). Nearby this convergence point of low fitness, there were 40,487 genotypes were in between the lowest split tree saddle (lowest of the top-to-bottom saddles), the highest join tree saddle (highest of the bottom-to-top saddle), -0.703 and -0.729, respectively. These genotypes did not form a single connected component of the full data graph, but nearly so: the largest component contained 40,039 of them (98.9%), and most of the remaining 426 components were single genotypes (405). Thus, the fitness = -0.714 point is the point of lethality, and the fitness valleys dropping down from this vast sea of low fitness are perturbations most parsimoniously explained by experimental noise (grey square in **Fig 5**). The accuracy of fitness measurement for genotypes with low fitness is approximately the difference between the point of lethality and the lowest measurement value (median -global minima, or -0.714 --1.175 = 0.461), suggesting that genotypes within +/-0.461 of the point of lethality should be considered as non-functional genotypes indistinguishable from lethal ones. In other words, of the small peaks, those with fitness smaller than the median reflected threshold, or < -0.253, cannot be distinguished from lethal genotypes due to experimental noise.

The abundance of stop codons in single-genotype fitness peaks indicates that they are most parsimoniously explained by experimental noise rather than being true fitness peaks. Indeed, the number of these isolated peaks is sensitive to slight perturbations in the threshold value used by Papkou [36] that defines non-functional genotypes (**Fig 6A**). Taking the threshold fitness value of -0.253 reduces the number of fitness peaks on the landscape from 514 to 158. Furthermore, our threshold of -0.253 at first pass appears to be a better threshold because it cuts off the hockey stick-like relationship between standard error and fitness right at the inflection point (**Fig 6B**). To better take into account experimental noise, we extended the Papkou et al. 2023 analysis by considering fitness uncertainty in discrimination between functional and non-functional genotypes. Fitness measurements are not perfect and we test how often genotypes can appear below the chosen threshold. After the Benjamini–Yekutieli (BY) correction for multiple testing, we found that both the Papkou and the Topographer graph peaks near the threshold vanish even with a moderate false discovery rate cutoff of 5% (**Fig 6C–D**).

**Fig 6.**
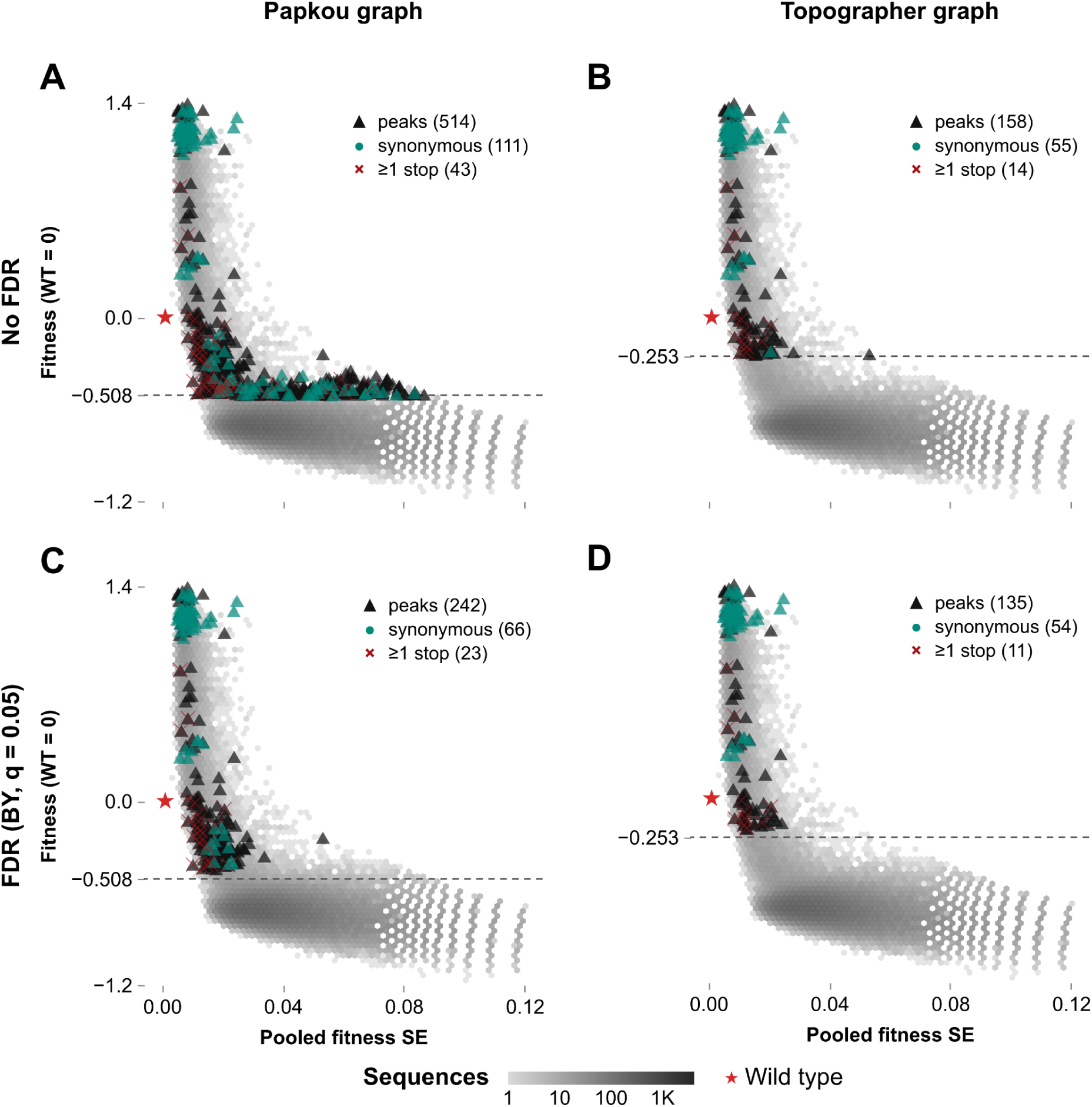
Impact of experimental noise on discovery of fitness peaks. The fitness estimate of a genotype is plotted against the pooled standard error of replicas of the fitness measurement. **A)** Papkou graph (threshold -0.508); **B)** Topographer graph (threshold -0.253) with a point-estimate threshold; **C** and **D** are the same thresholds with Benjamini–Yekutieli (BY) correction at q = 0.05. Black triangles mark peaks; the red star marks the wild type.

The merge trees reported here were based on comparing the exact reported fitness values without considering measurement uncertainty. This means that some fitness peaks in the merge tree representation of the Papkou dataset (**Figs 3–5**) should be merged together, if the fitness values of the peaks are not significantly different from the fitness value of the saddle point between them. Taking measurement uncertainty into account when constructing merge trees is an unresolved problem in topological theory [70] and is beyond the scope of this work. Thus, we apply merge tree simplification based on the persistence diagram distance which is the simplest and computationally cheapest approximation of a full solution [71]. We performed a parametric fitness bootstrap on the Topographer-FDR graph (**Fig 6D**). Each genotype’s raw fitness was independently redrawn from a normal distribution of the growth-rate and its pooled standard error across the six replicates for each genotype on the graph without resampling edges (**Fig 7A**). From 10,000 draws we rebuilt the split tree and its persistence diagram , and took the confidence band c as the 95th percentile of the bottleneck distances between these diagrams and the nominal persistence diagram [72].

**Fig 7.**
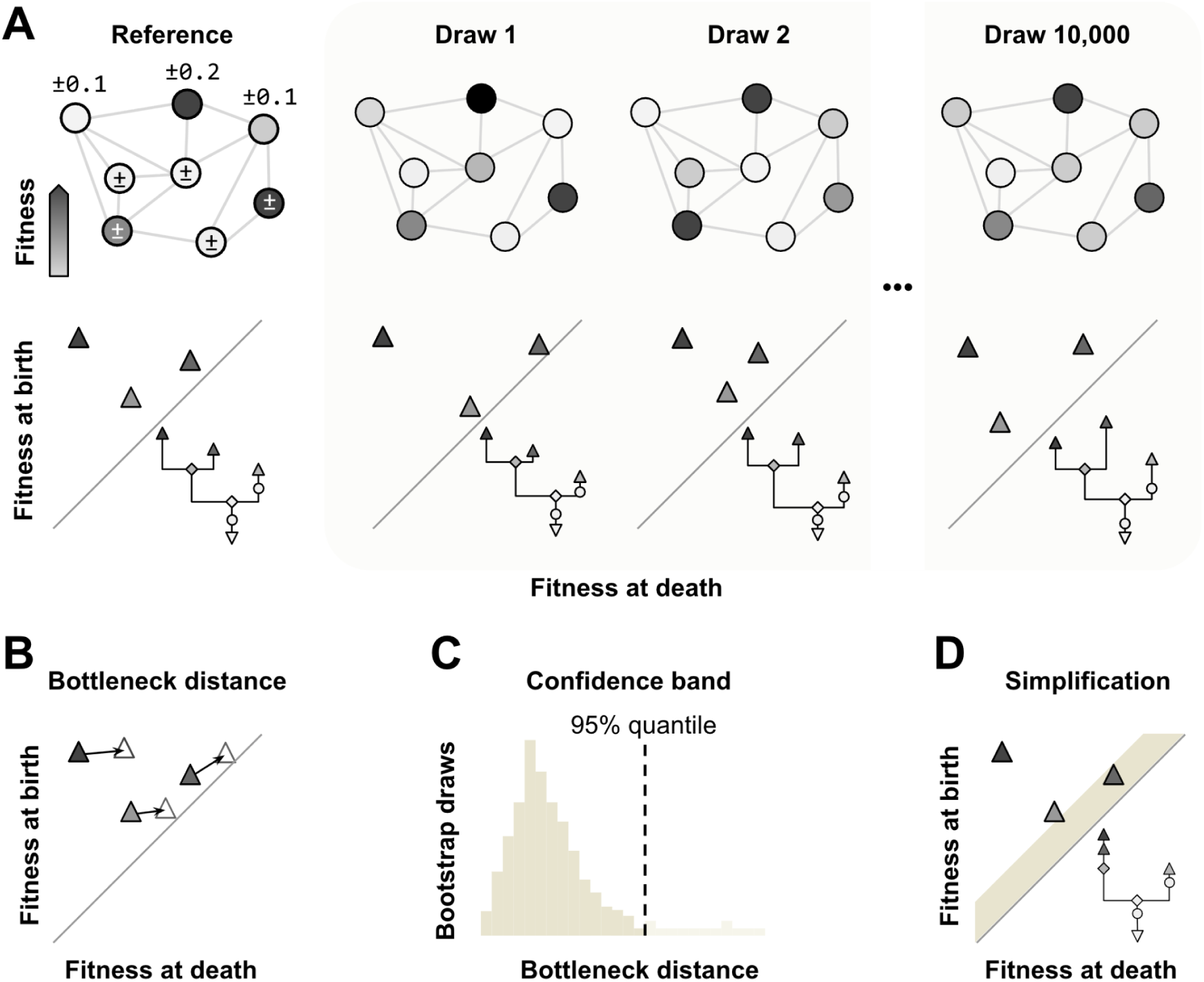
Merge tree simplification with a parametric fitness bootstrap. **a)** Each genotype fitness has some uncertainty (standard error). Individual fitness values were resampled around the mean value under a normal distribution assumption with the edge structure left unchanged. Each resampling draw produces a slightly different merge tree and persistence diagram compared to the one derived from the reference graph. **b)** Next, the bottleneck distance between the reference persistence diagram and every draw diagram is calculated producing a distribution of distances. The 95% quantile of all bottleneck distances is the confidence band radius c. Peaks whose persistence (fitness difference to their saddle point) is at most twice the radius (2c, the band shown in yellow) are merged, resulting in a simplified merge tree that is robust to the experimental noise of fitness measurements.

The bottleneck distance measures how far apart two persistence diagrams are (**Fig 7B**): it is the largest shift needed to match each peak (birth and death points) of one diagram to a peak of the other or to the diagonal, under the best matching. A small confidence band means that peak persistences barely move under fitness noise (**Fig 7C–D**). Nominal peaks with persistence strictly greater than twice the confidence band (2c = 0.551) were retained; the remaining terminal branches (leaves) were absorbed into their respective saddle points (**Fig 8A**). When taking into account experimental noise in this manner, 29 of 135 peaks were retained (**Fig 8B**; **Table 2**).

**Fig 8.**
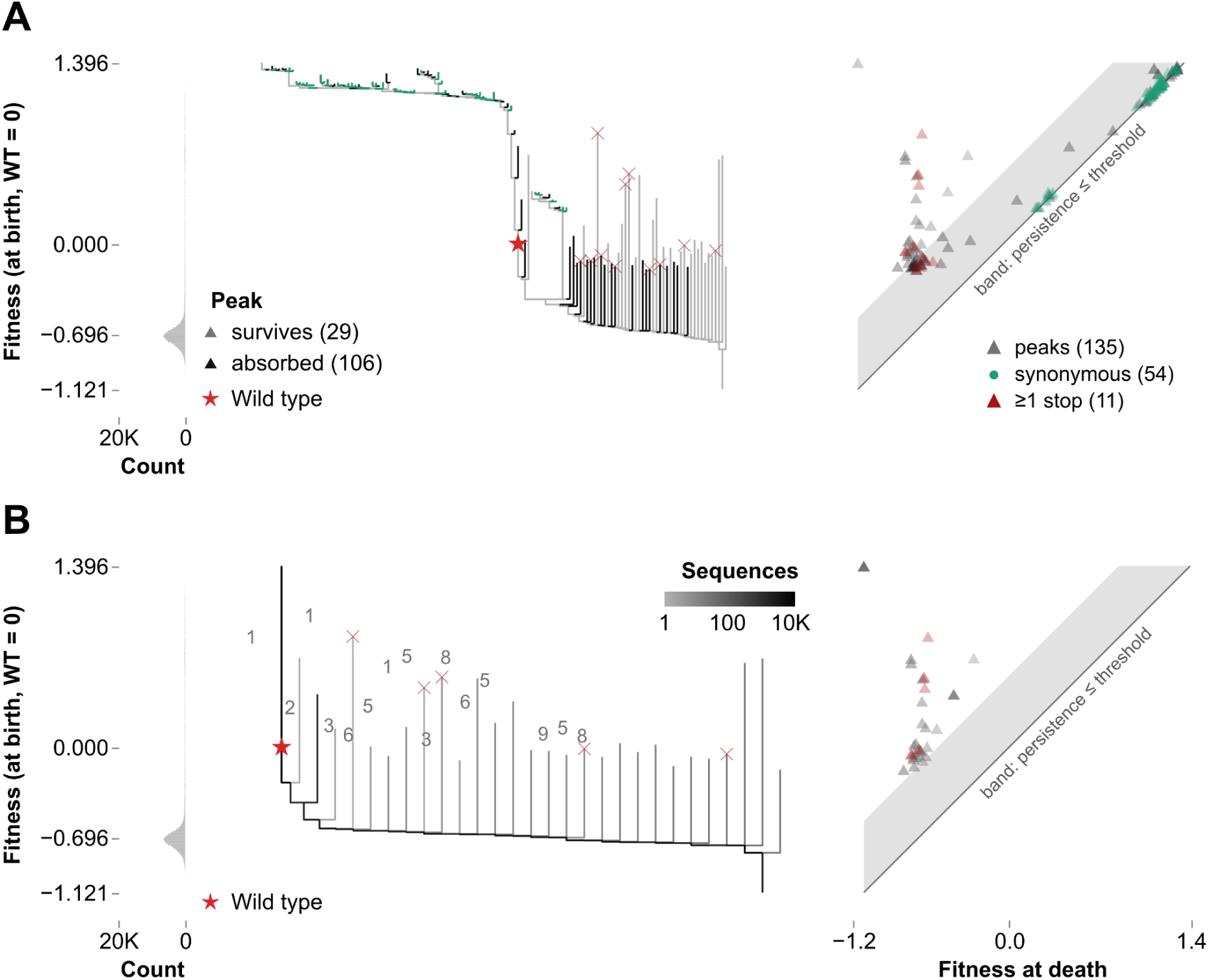
Split tree and its persistence diagram of folA data using the fitness threshold identified from experimental noise. The split tree and persistence diagrams of the Topographer-FDR graph (**Fig 6D**) without (A) and with (B) bootstrapping for experimental noise.

**Table 2.**
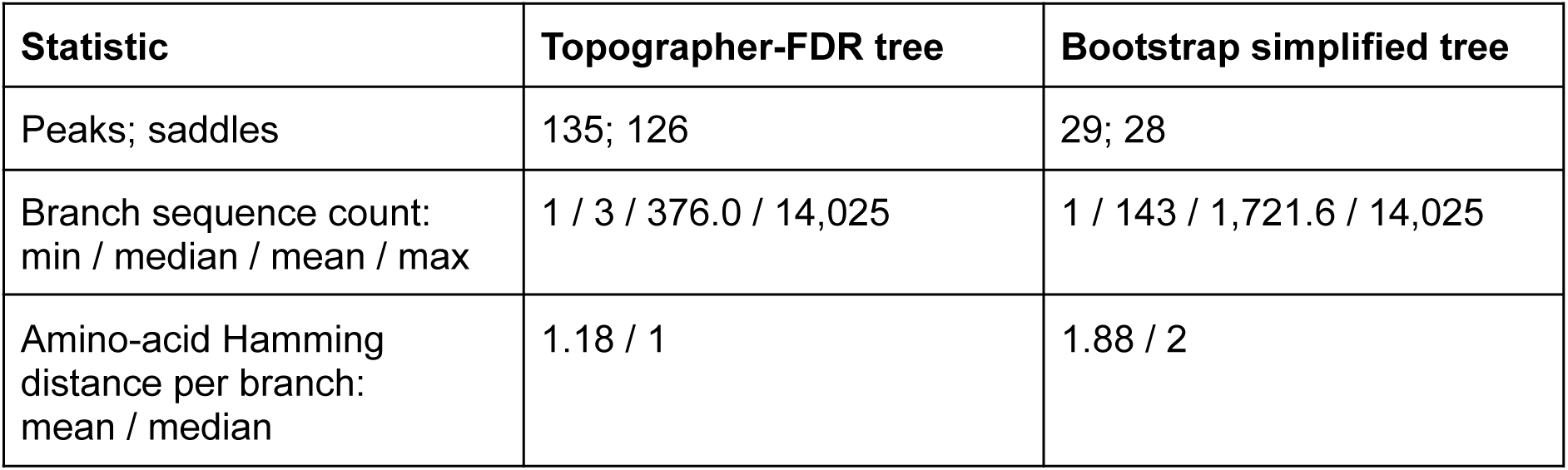
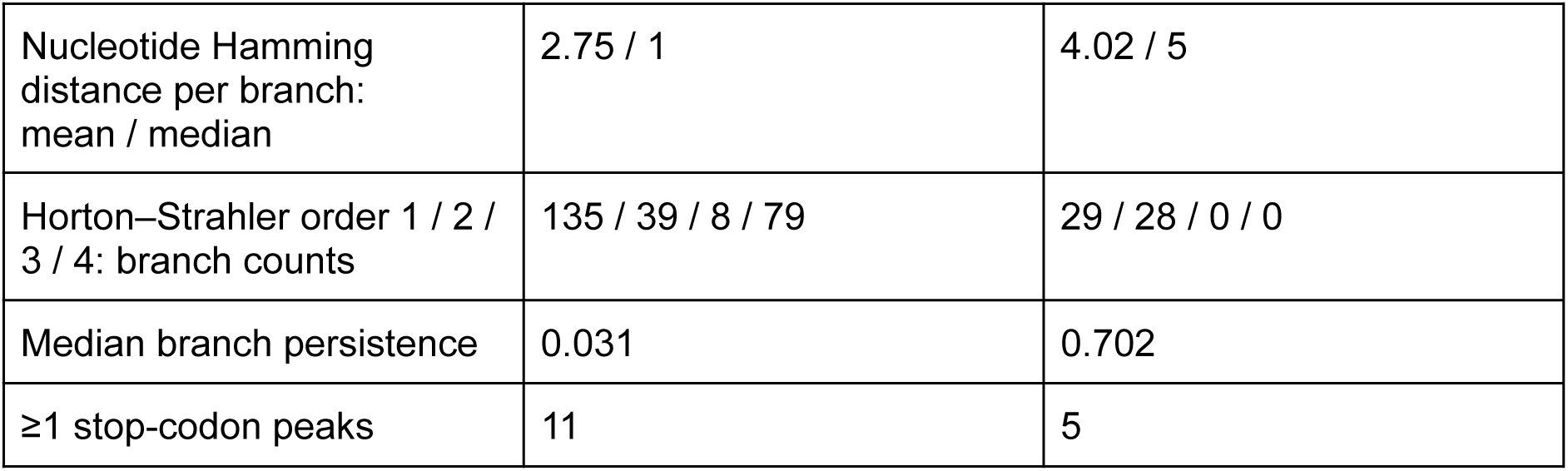
Descriptive statistics of the FDR-controlled Topographer split trees. Data is shown for the BY-filtered and bootstrap-band simplified trees (B = 10,000; seed 20261019; band quantile 0.95). A branch is one tree edge segment after terminal-branch absorption. Amino-acid and nucleotide distances are Hamming distances between a branch’s two critical endpoints. Branch persistence is the fitness difference between each peak’s birth and its death saddle.

| **Statistic** | **Topographer-FDR tree** | **Bootstrap simplified tree** |
|---|---|---|
| Peaks; saddles | 135; 126 | 29; 28 |
| Branch sequence count:<br>min / median / mean / max | 1 / 3 / 376.0 / 14,025 | 1 / 143 / 1,721.6 / 14,025 |
| Amino-acid Hamming distance per branch:<br>mean / median | 1.18 / 1 | 1.88 / 2 |
| Nucleotide Hamming distance per branch:<br>mean / median | 2.75 / 1 | 4.02 / 5 |
| Horton–Strahler order 1 / 2 / 3 / 4: branch counts | 135 / 39 / 8 / 79 | 29 / 28 / 0 / 0 |
| Median branch persistence | 0.031 | 0.702 |
| ≥1 stop-codon peaks | 11 | 5 |

## Discussion

The simplified Topographer-FDR split tree reveals the following features of the folA fitness landscape. Sequence space of the codons of the DHFR active side is best characterised as having two ascending fitness ridges (**Fig 9A**) with the vast majority of all genotypes being part of a vast fitness valley. Two fitness ridges ascend from this death valley of non-functional genotypes, the highest one contains 94% of all functional genotypes, including the *E. coli* wildtype genotype and culminates in the KEM (AAG GAA ATG) sequence with fitness of 1.39 at the summit (**Fig 9B**). The second minor ridge with TCL (ACC TGT CTT) at the peak has a fitness of 0.41 (**Fig 9C**), substantially lower than the global maximum. These two peaks are joined through a saddle point on the fitness landscape: the SCQ (AGT TGC CAA) sequence with a fitness value of -0.43.

**Fig 9.**
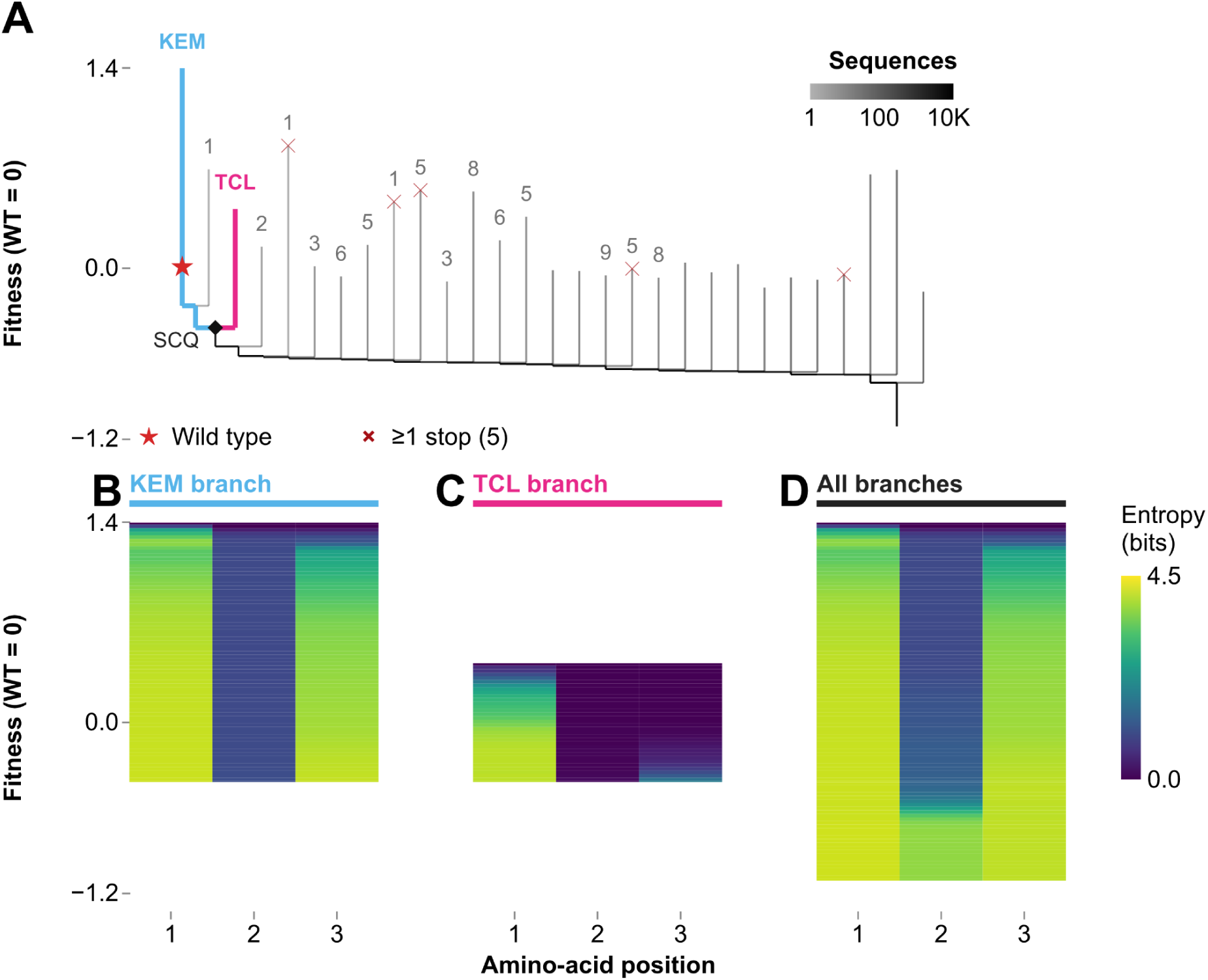
Top-down entropy sweep in the simplified Topographer graph merge tree. A) There are 12,907 (12,185 on KEM and 722 on TCL) functional sequences located on the KEM and TCL fitness ridges out of a total of 12,952 functional genotypes on the split tree. The numbers on branches show the total branch vertex counts: functional and non-functional. Entropy of amino acid positions per amino acid sites are shown for the KEM (B) and the TCL (C) fitness ridges and for all branches of the simplified tree (D).

We also note that the current assumption in the original study that sequencing read counts are binomially distributed may not be accurate. First, the binomial distribution assumes that all sequencing read draws are independent. However, all genotypes are sequenced in a single pool (on an Illumina chip), which violates this assumption. A multinomial distribution is a mathematically more appropriate way to describe the underlying process of data acquisition [73]. Second, a binomial distribution assumes that a DNA fragment landing on a chip is strictly proportional to its frequency. In reality, technical biases, like uneven amplification, introduce extra variation [74]. This additional variation, known as overdispersion, can be estimated from the technical replicates and added to the multinomial distribution producing a Dirichlet-Multinomial [75].

The split trees using a corrected fitness threshold and taking into account experimental results resulted in substantially fewer single-genotype fitness peaks. Nevertheless, some of these peaks still correspond to genotypes with stop codons. Even FDR control on the landscape and the tree simplification was not able to remove them. In our opinion, this likely represents measurement uncertainty of the following type. The original experiment did not barcode the measured genotypes and relied on sequencing of the genotypes of the fitness landscape itself to track the rate of growth of each genotype, as opposed to following a lineage-barcoding design [76]. Thus, any molecular compensation of even a single bacteria encoding a lethal genotype would lead to the sequence strategy detecting a measurable rate of growth for that genotype, because one would not be able to differentiate between different bacterial sub-populations. The alternative explanation of stop codon read-through [36] appears to be a less parsimonious explanation in the context of the stop-codon containing fitness peaks being single-genotype peaks in an otherwise lethal area of the fitness landscape. Similarly, fitness peaks defined by a synonymous change from neighboring genotypes did not survive the enhanced noise-cleaning steps, consistent with lack of impact of synonymous substitutions on fitness in other measured fitness landscapes [16,17,77–79], but see [80]. Overall, the simplification by parametric fitness bootstrap on merge tree persistence diagrams supports this hypothesis yielding only two branches that combined together host almost all functional sequences on the graph (**Fig 9**). However, a definitive conclusion would require a replication of the initial experiment utilizing a barcoding strategy that would allow for the recovery of genotype-specific measurement error rates.

This representation of the *folA* active site landscape as a simple set of two fitness peaks connected on one fitness ridge contrasts sharply with the original representation by the authors of the dataset as “rugged and complex” [36]. One reason for this discrepancy is a key methodological difference in how we described the fitness landscape data. The original study focused on the identification of fitness peaks defined by comparing the fitness values of genotypes with their single-mutation neighbors. This approach could not place these fitness peaks in a larger landscape context and lacked a big-picture outlook. By contrast, the use of merge trees allowed the description of the entire fitness landscape at scale, placing the fitness measurements into a multidimensional context. The split tree representation coupled with persistence diagrams and biologically-relevant genotype characteristics identified many of these “fitness peaks” as likely artifacts most parsimoniously explained by statistical noise or experimental error. This highlights the power of topological data analysis [81] for the global description of combinatorial fitness landscapes, and merge trees being a useful tool available to researchers seeking to understand the topology or biological interpretation of combinatorial fitness landscapes. The Topographer set of tools is freely available for use and can be applied to any existing or future combinatorial fitness landscape dataset.

## Materials and Methods

### Fitness estimation and graph construction

We used the demultiplexed sequence counts of Papkou et al. (2023), retaining the published preprocessing and growth-rate estimation model. For each genotype, we pooled before- and after-selection observations from six replicate populations and fitted a grouped binomial generalised linear model [82] with a common intercept and slope, an approach analogous to regression-based scoring of time-series deep mutational scanning data [83]:

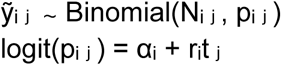

Here yᵢⱼ is the raw genotype count, Dᵢⱼ = nⱼ − yᵢⱼ is its complement in the original sample total, ỹᵢⱼ = max(yᵢⱼ, 1), and Nᵢⱼ = ỹᵢⱼ + Dᵢⱼ. Complements were calculated before zero-count replacement. Time was measured in generations. The slope rᵢ describes the change in log-odds read share per generation. Relative fitness was sᵢ = rᵢ − rWT. The pooled slope’s Wald standard error supplied genotype-specific uncertainty.

These per-genotype fits use the same binomial logit model as [36], with all replicate observations of a genotype fitted together, with the exception that our fits omit the wild-type contrast term (type × time) used by Papkou et al. (2023). In that original model each genotype’s slope is estimated relative to the wild type, so the wild type itself has no standard error (it cannot be contrasted with itself). Fitting each genotype’s own slope, including the wild type, gives the wild type its own growth-rate slope and standard error. The resulting relative fitness, *s*, reproduces the ranking of the published fitness *m* (Spearman ρ = 1.000), and our standard error matches their published *m_se* in rank (Spearman ρ = 1.000) (**S1 Fig**).

Graph vertices represented distinct measured DNA genotypes, including the wild-type sequence. An undirected edge joined two vertices when their DNA sequences differed at exactly one nucleotide. This full graph contained every measured genotype. For the Papkou graph and the Topographer graphs, we then selected edges and the largest component, following the procedure of Papkou et al. (2023). For the Papkou graph, a genotype was functional when its raw fitness was at or above the published threshold. For the Topographer graphs, a genotype was functional when its raw fitness was at or above the threshold T = 2 median(s) − min(s). The median and minimum were calculated across measured genotypes, each counted once. This heuristic reflects the minimum through the median, assuming an approximately symmetric spread of nonfunctional measurements. Saddle positions provided a consistency check.

At each fixed threshold T we tested the one-sided hypothesis that a genotype’s true fitness does not exceed T, using z = (s − T)/se_pooled and a Normal upper-tail p-value, with p set to 1 for genotypes below T. These p-values were adjusted across all measured genotypes by the Benjamini-Yekutieli procedure [84] at a nominal false-discovery rate of 0.05. In the Topographer-FDR graph, a genotype at or above T was functional only when its adjusted p-value was at most 0.05; genotypes at or above T that failed the test (uncertain) were treated as non-functional. A scan of this FDR target from 0 to 1, recording the resulting proportions of functional, uncertain and non-functional genotypes (**S2 Fig**).

We followed the fitness landscape graph construction from the Papkou et al. 2023 to make our results comparable. A graph edge was retained when at least one of its endpoints was functional, so functional–functional and functional–non-functional edges were kept and edges joining two non-functional genotypes were discarded. Vertices left with no retained incident edge were excluded. Among the remaining connected components we retained the component with the greatest number of vertices; a tie, if it occurred, was broken by the lexicographically smallest minimum DNA identity, which was applied only once. This rule kept non-functional neighbours of functional genotypes—the fringe—but excluded edges joining two non-functional genotypes. Retained genotypes kept their measured (raw) fitness, a value clamped at the threshold was stored as metadata only and was not used in tree or persistence calculations.

### Trees and sequence annotations

Split trees tracked connected superlevel components as the fitness threshold decreased; join trees used the corresponding increasing sublevel scan [59]. Under the elder rule [67], a peak was paired with the saddle where its component joined a component born at a higher maximum. Ordinary H₀ persistence was the birth–death fitness difference. We computed the ordinary elder-rule pairs and then closed the global maximum’s pair at the global minimum (the root) by convention. Branch span instead measured the fitness difference between adjacent displayed critical points.

Branch counts recorded genotypes assigned to individual branches. Horton–Strahler order [68,69] was one at terminal branches. Below a merger, the largest incoming order increased by one when it occurred at least twice. Orders were recalculated after simplification. Branch vertex counts by Horton–Strahler order (**S3 Fig**). DNA and amino-acid Hamming distances [85] compared persistence endpoints. Endpoints were classified as synonymous when DNA distance was positive and amino-acid distance was zero. Peak stop-codon annotations indicated whether the peak genotype contained at least one stop codon.

For ridge diversity, summit-side genotype populations were fixed strictly above their common saddle using simplified-tree assignments. At each threshold, members with measured fitness at least that threshold contributed equally. Positional (Shannon) entropy [86] was:

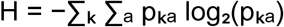

Here pₖₐ is the frequency of state *a* at position *k*. Amino-acid encoding distinguished all three stop codons. Positional entropy of the Full and Papkou graphs without FDR control (**S4 Fig**).

### Resampling and simplification

On the fixed graph constructed with the revised functional threshold, we drew B = 10,000 parametric bootstrap replicates [87] with seed 20261019, independently sampling:

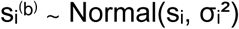

Here σᵢ is the pooled slope’s Wald standard error. We rebuilt each split tree and persistence diagram. The bottleneck distance is d_B(D1, D2) = inf over matchings γ of sup over points x of ||x − γ(x)||∞, with unmatched points matched to the diagonal [71,72]. We computed this exact L∞ distance with a custom implementation in Topographer, using bipartite matching. A point matched to the diagonal costs half its persistence. The implementation requires finite birth and death coordinates, so the global maximum’s pair is closed at the global minimum (the root of the Topographer split tree) and that closed pair is included in both the nominal diagram D₀ and each resampled diagram Dᵦ. From the bottleneck distances [71] between resampled diagrams Dᵦ and the nominal diagram D₀, we defined:

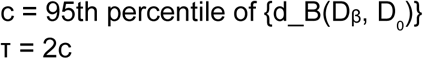

Following the confidence-band motivation of [72], nominal peaks cleared this approximate parametric band when persistence was strictly greater than τ. We absorbed failing branches into the surviving lower structure or root and contracted redundant saddles, preserving sequence identities and fitness.

Sensitivity was assessed by counting peaks exceeding each persistence threshold (**S5 Fig**) and varying the bootstrap quantile used to define that threshold. Supplementary flat-landscape draws used zero means with the same uncertainties and graph and were compared with the nominal diagram (**S6 Fig**). Diagnostics for the band quantile (**S7 Fig**).

We used BarSeqFit for fitness estimation and Topographer for graph topology, trees and persistence. Software versions and resampling parameters are specified in the Supplementary Methods. Diagnostics for the Papkou graph (**S8-S10 Figs**). Leaf swarms for the Papkou and Topographer trees with and without FDR are shown in **S11-S14 Figs.** Fitness of genotypes carrying glutamine or a stop codon at positions 26–28, with Papkou graph peaks marked, is shown in **S15–S17 Figs.**

## Data availability

The amplicon sequencing reads from Papkou et al. (2023) are in the NCBI Sequence Read Archive (BioProject PRJNA998088; also indexed at the European Nucleotide Archive under the same accession). The published fitness estimates (m, m_se) and the raw read-count tables used in this study are in the Zenodo record “Code to reproduce data analyses and figures for manuscript “A rugged yet highly navigable landscape” [88] (CC BY 4.0). Analysis code for this article is available at https://github.com/igorsdub/dubanevics2026topological and archived on Zenodo (https://doi.org/10.5281/zenodo.24707933). Derived outputs generated in this study, including the per-genotype growth-rate table, the functional-classification tables, and the figure source files, are archived on Zenodo (https://doi.org/10.5281/zenodo.24706070). The Topographer package is available at https://github.com/oist/topographer and archived on Zenodo (https://doi.org/10.5281/zenodo.24548494). BarSeqFit is available at https://github.com/oist/barseqfit and archived on Zenodo (https://doi.org/10.5281/zenodo.24548492). The code repositories are released under the MIT license; the derived-data record is released under CC BY 4.0.

## Acknowledgments

We thank the developers of ceREEBerus (Munch E, https://github.com/MunchLab/ceREEBerus), TTK (The Topology ToolKit, https://topology-tool-kit.github.io/) and GUDHI (The GUDHI Project) for software that informed the design of our methods and was used to cross-check implementations in tests. I.D. thanks Colm Connaughton for critical discussions on the topology of dynamical systems; Ezra Miller for introducing persistent homology for “shape” quantification; and Soheil Keshmiri for feedback on uncertainty estimation in logistic growth models.

## Author contributions

I.D. and F.A.K designed and executed the study, O.D. and A.R.E. participated in the design of topological data analysis and statistics. All authors participated in the drafting of the manuscript.

## Supplementary Information

### Fitness estimation and graph construction

We used the demultiplexed genotype counts from [36] after source preprocessing. Each genotype had before- and after-selection observations from six replicate populations.

Sample totals included all mapped reads. For raw genotype count yᵢⱼ and sample total nⱼ, we calculated Dᵢⱼ = nⱼ − yᵢⱼ before replacing zero genotype counts by one. The grouped response was (ỹᵢⱼ, Dᵢⱼ), where ỹᵢⱼ = max(yᵢⱼ, 1); its total could therefore exceed nⱼ by one.

We fitted each genotype’s pooled observations with a binomial logit model,

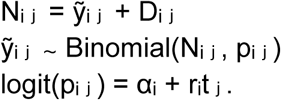

The intercept and slope were shared across replicates, with 3.52 generations between sampling times. The slope rᵢ measured the change in log-odds read share per generation. Wild-type-relative fitness was sᵢ = rᵢ − rWT. The genotype-specific uncertainty σᵢ was the model-based Wald standard error of the pooled slope (se_pooled), including for the wild type. Thus σᵢ was SE(rᵢ); independent perturbations omitted uncertainty and covariance from the shared wild-type subtraction. This uncertainty entered the scalar perturbations below; subtracting a common wild-type estimate translated the nominal landscape without changing persistence.

These per-genotype fits omit the wild-type contrast term (type × time) used by [36], so the wild type also receives its own growth-rate slope and standard error. The resulting relative fitness s reproduces the ranking of the published fitness m (Spearman ρ = 1.000), and our standard error matches their published m_se in rank (Spearman ρ = 1.000) (**S1 Fig**).

Graph vertices were all measured DNA genotypes, and edges joined genotypes that differed by a single-nucleotide substitution. For the Papkou graph and the Topographer-FDR graph, an original edgeFor the Papkou graph and the Topographer graph, an original edge {u,v} was retained when at least one endpoint was functional. In the Papkou graph, a genotype was functional when sᵢ was at least the published threshold, so the edge was kept when max(sᵤ,sᵥ) ≥ −0.507774; in the Topographer-FDR graph, a genotype was functional when it was in the functional class defined below.in the Topographer graph, a genotype was functional when it was in the Functional class defined below. We retained its endpoints and selected the connected component with the greatest number of vertices. This rule included non-functional neighbours of functional genotypes but excluded edges joining two non-functional genotypes. The revised functional threshold was T = 2μ̃ − g, where μ̃ and g were the median and minimum of sᵢ across all measured genotypes of the Full graph, each counted once; T was rounded to six decimals (T = −0.253159). This heuristic reflected the below-median spread; saddle positions checked its consistency. All retained scalar values remained unchanged.

Functional threshold and uncertain functional sequences around it

For each fixed threshold T, we tested for every measured genotype i the one-sided hypothesis H₀: sᵢ ≤ T against H₁: sᵢ > T, using zᵢ = (sᵢ − T)/σᵢ, with σᵢ the pooled standard error (se_pooled) above, and the Normal upper-tail p-value pᵢ = 1 − Φ(zᵢ). Genotypes with sᵢ < T were not tested and received pᵢ = 1. The p-values of all N = 261,333 measured genotypes of the Full graph, including those set to 1, formed one family and were adjusted by the Benjamini–Yekutieli procedure [84]: the Benjamini–Hochberg step-up factor N/k for the k-th smallest p-value was multiplied by c(N) = ∑ⱼ 1/j over j = 1, …, N (c(N) ≈ 13.05), and the adjusted values were made monotone in rank and capped at 1.

At the nominal false-discovery rate q = 0.05, a genotype was functional when sᵢ ≥ T and its adjusted p-value was at most q, uncertain when sᵢ ≥ T but its adjusted p-value exceeded q, and non-functional when sᵢ < T. Only functional genotypes counted for edge selection: uncertain genotypes were treated as non-functional, so they entered a graph only as neighbours of a functional genotype, and edges joining two non-functional genotypes were discarded. The proportions of functional, uncertain and non-functional genotypes across FDR targets from 0 to 1 are shown in **S2 Fig**.

In the Main text, this classification defines the Topographer-FDR graph at its threshold classification defines the Topographer graph at its threshold T = −0.253159. In the Supplementary diagnostics, the same test was also applied at the published threshold to the Papkou graph (**S3**, **S5** and **S9 Figs**); the Papkou graph of the Main text uses the point-estimate rule sᵢ ≥ −0.507774 without this test.

We used the Benjamini–Yekutieli procedure rather than the Benjamini–Hochberg procedure [89]. The Benjamini–Hochberg procedure controls the FDR when the test statistics are independent or positively regression dependent on the subset of true null hypotheses (PRDS; [84]). The Benjamini–Yekutieli procedure controls the FDR under arbitrary dependence, at the cost of the additional factor c(N). Here all p-values share the pooled-error model, and neighbouring genotypes may be correlated; because we did not assess the dependence structure, we used the conservative procedure.

### Trees and sequence annotations

Decreasing superlevel scans produced split trees; increasing sublevel scans produced join trees. At a split-tree merger, the elder component continued and younger components were paired with the saddle. For birth b and death d, ordinary H₀ persistence was b − d. The global maximum was paired with the global minimum by finite-root convention; the opposite scan used the corresponding opposite-extremum closure.

Displayed branches connected adjacent critical points, with span equal to their absolute fitness difference. Branch counts included the upper endpoint and assigned interior genotypes, excluding the lower endpoint; the root was treated separately. These counts differed from mutation-edge counts and elder-rule persistence. Horton–Strahler order was one for terminal branches. At a merger with maximum incoming order h, the outgoing order was h + 1 when at least two incoming branches had order h, and h otherwise, including multifurcations. Simplified-tree orders used the simplified topology.

Persistence endpoint Hamming distances counted nucleotide or amino-acid mismatches between paired birth and death genotypes. Adjacent-saddle annotations instead used the first saddle below a peak. Endpoints were classified as synonymous when DNA Hamming distance was positive and amino-acid Hamming distance was zero. DNA genotypes remained distinct. Translation used 20 amino acids and three separate stop states: TAA = %, TAG = ^ and TGA = &. A peak’s binary stop flag indicated at least one stop codon in that genotype.

For each nominated summit, we fixed its ridge population from band-simplified-tree assignments strictly above the common saddle joining the summits. The two summit-side populations were disjoint and excluded the saddle and shared lower structure. At threshold t, members with raw fitness ≥ t contributed equally; connectivity was not recalculated. For state frequencies pₖₐ(t),

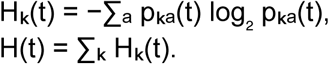

Zero-frequency terms contributed zero. Nucleotide states were A, C, G and T, and amino-acid states were the 23 symbols above. This summed marginal positional diversity was not the joint entropy of complete sequences.

### Resampling and simplification

For each of B = 10,000 draws, with random seed 20261019, we independently sampled sᵢ⁽ᵇ⁾ ∼ Normal(sᵢ, σᵢ²) on the fixed Topographer-FDR graph and rebuilton the fixed Topographer graph and rebuilt its split tree and ordinary H₀ diagram. We computed δᵦ = d_B(Dᵦ,D₀), the bottleneck distance to the nominal diagram D₀. Off-diagonal matching used L-infinity cost; a point of persistence p could match to the diagonal at cost p/2. Bottleneck distance minimised the largest matching cost. We defined c = Q₀.₉₅({δᵦ}) and τ = 2c, retaining nominal peaks with persistence strictly greater than τ.

This approximate parametric band follows the confidence-set motivation of Fasy et al. (2014); independent Normal perturbations omit cross-genotype covariance and condition on graph selection, so exact simultaneous coverage is not assumed. Supplementary flat draws used zero means with the same σᵢ and fixed graph. Both observed and flat draws were compared with the nominal diagram D₀, while only observed-landscape distances determined c (**S6 Fig**).

We simplified the nominal tree directly by absorbing failing branches into surviving lower structure or the root and contracting redundant merger saddles. Genotype identities and measured scalars were preserved, with assigned genotypes transferred to receiving structure. Branch counts and orders were recalculated. Recomputed persistence pairs verified the surviving nominal pairs without refitting fitness.

We calculated N(τ) = ∑ᵢ 1{pᵢ > τ} for nominal persistence values pᵢ (**S5 Fig**), and τ(q) = 2Q(q)({δᵦ}). The empirical q = 0 quantile was the minimum observed distance. This scan measured sensitivity to the band quantile, rather than Monte Carlo convergence (**S7 Fig**).

Count estimation used BarSeqFit version 0.2.1, and topology, trees and persistence used Topographer version 0.5.1 (Zenodo concept DOIs https://doi.org/10.5281/zenodo.24548492 and https://doi.org/10.5281/zenodo.24548494). Graph objects used rustworkx version 0.18.1 [90], and tree layouts used iplotx version 1.8.0 [91].

## Supplementary figures

**S1 Fig.**
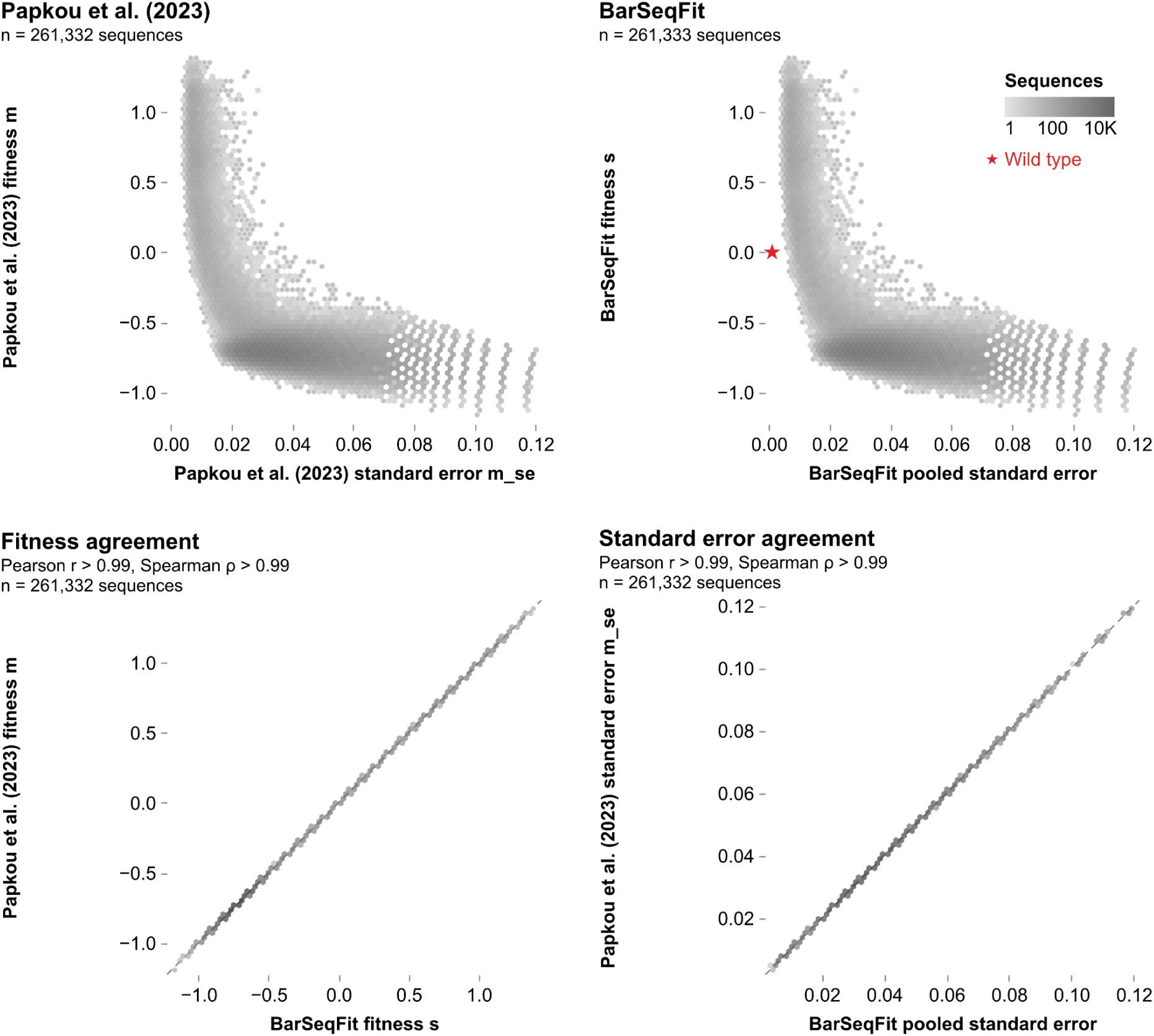
Original Papkou data versus refitted data with BarSeqFit. Top: fitness against standard error as a hexagonal density, for Papkou et al. (2023) fitness m against their standard error m_se (left; 261,332 genotypes) and for BarSeqFit fitness s against the pooled standard error (right; 261,332 genotypes); the red star marks the wild type. Bottom: agreement of the two estimates, Papkou m against BarSeqFit s (left) and Papkou m_se against the BarSeqFit pooled standard error (right), each with a dashed y = x line (Pearson r = 1.00 and Spearman ρ = 1.00 in both panels). Colour gives the number of genotypes per bin.

**S2 Fig.**
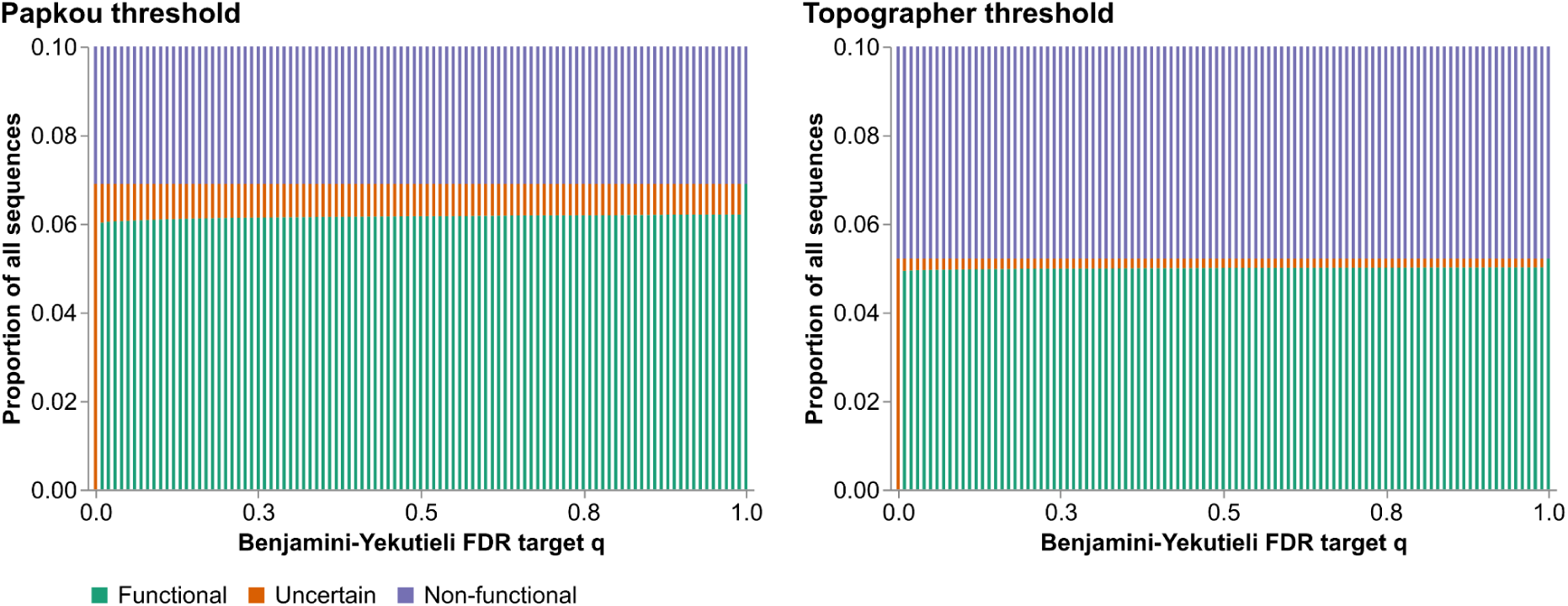
Class proportions against the Benjamini–Yekutieli FDR target. Proportions of all genotypes: functional, uncertain and non-functional at q from 0 to 1 in steps of 0.01, for the Papkou threshold (−0.507774; left) and the Topographer threshold (−0.253159; right). The y-axis is the proportion of all genotypes and is clipped at 0.1, so the non-functional band is cut at the top.

**S3 Fig.**
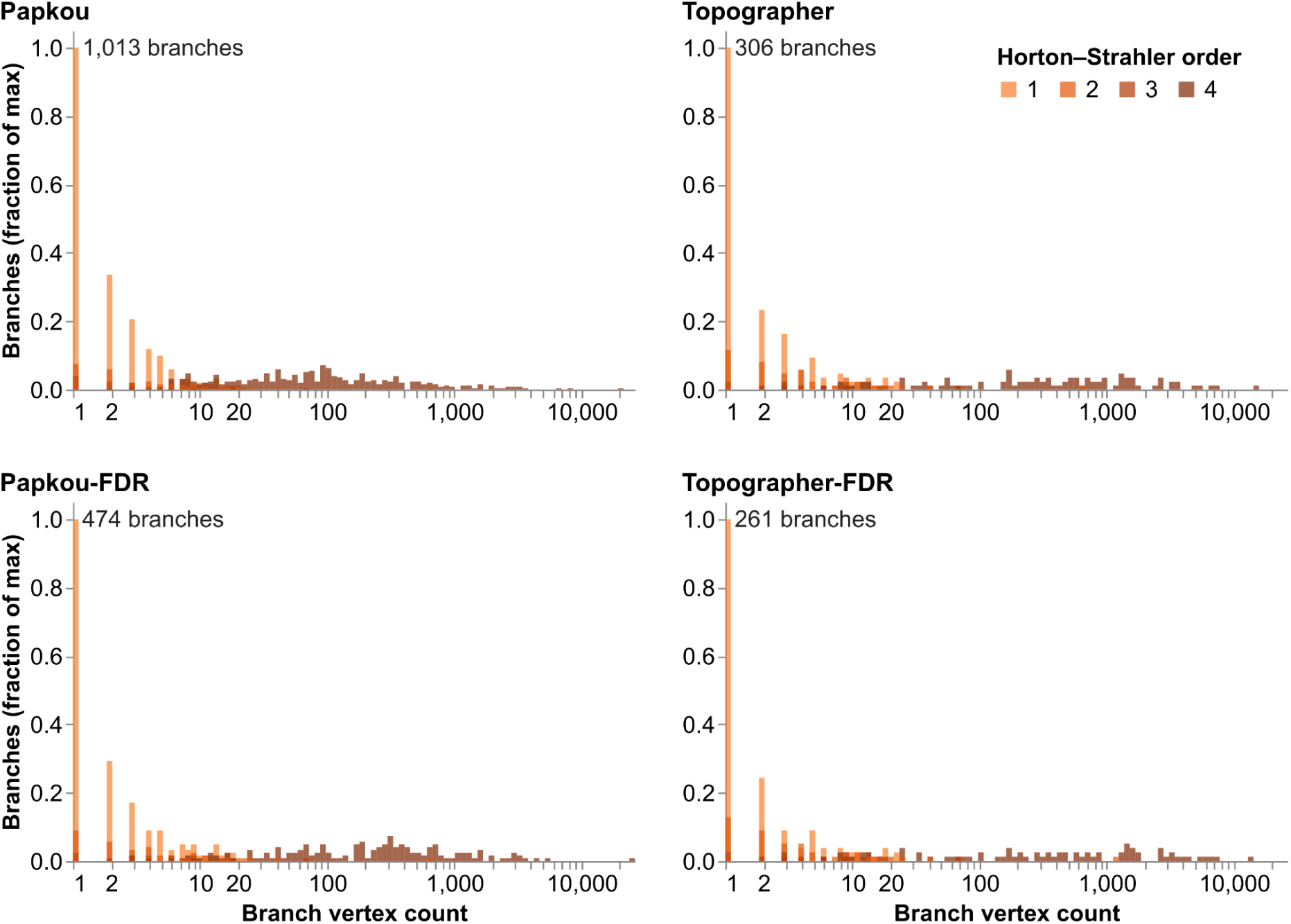
Branch vertex counts by Horton–Strahler order. Histograms of branch vertex counts on the split trees of the Papkou graph (left) and the Topographer graph (right), without FDR control (top) and with BY q = 0.05 (bottom). A branch is one tree edge. Bars of Horton–Strahler orders 1–4 are overlaid, not stacked, in the colours of the Horton–Strahler tree annotation. All panels share 100 bin edges (log-spaced when the counts are heavy-tailed); the y-axis is each panel’s count as a fraction of its tallest bar, and each panel states its total number of branches.

**S4 Fig.**
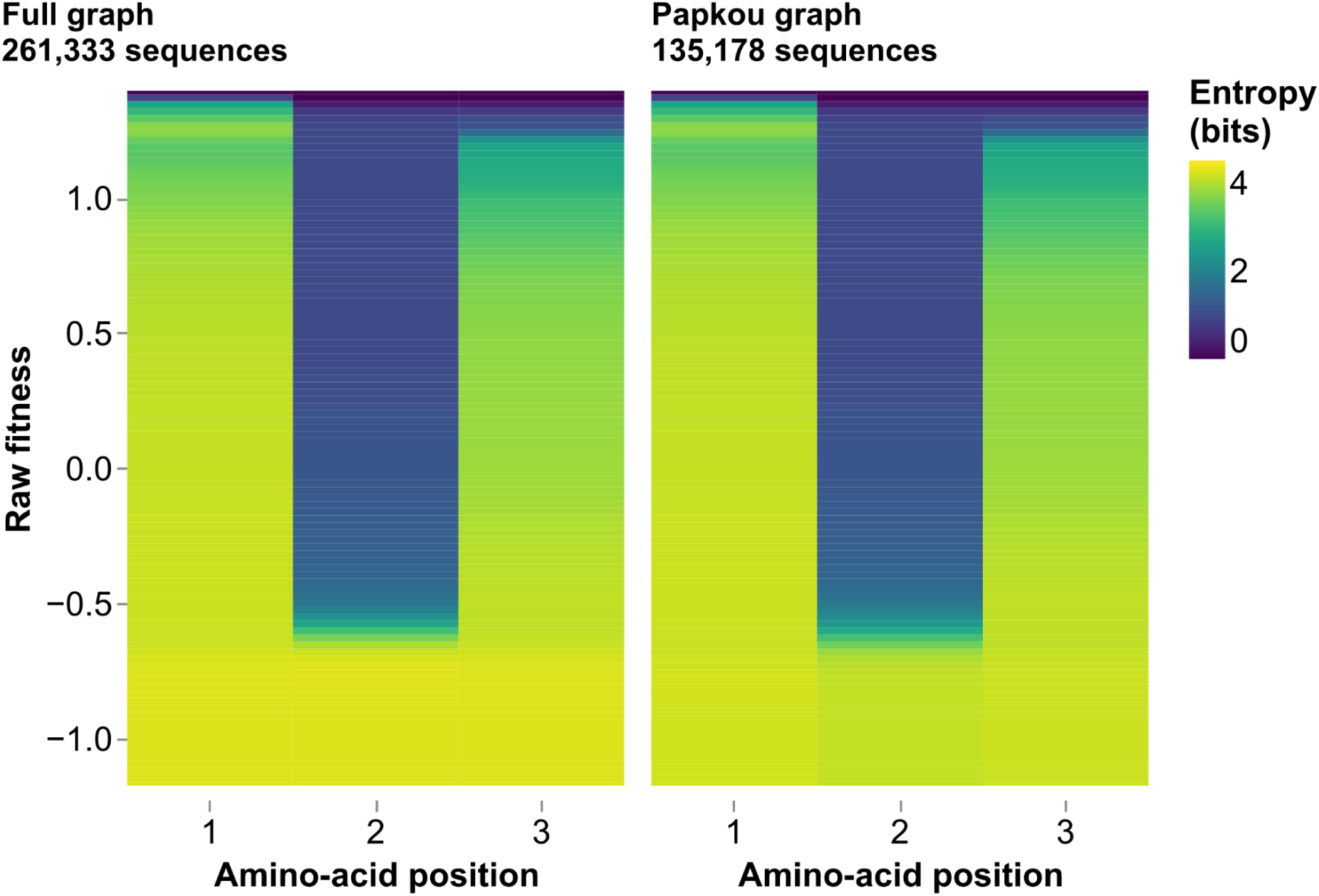
Positional codon entropy of the Full and Papkou graphs, without FDR control. Each cell is the Shannon entropy in bits of the amino acid at one codon position (x-axis), over the graph’s sequences with raw fitness at or above the value on the y-axis. Left: Full graph, 261,333 sequences; right: Papkou graph, 135,178 sequences.

**S5 Fig.**
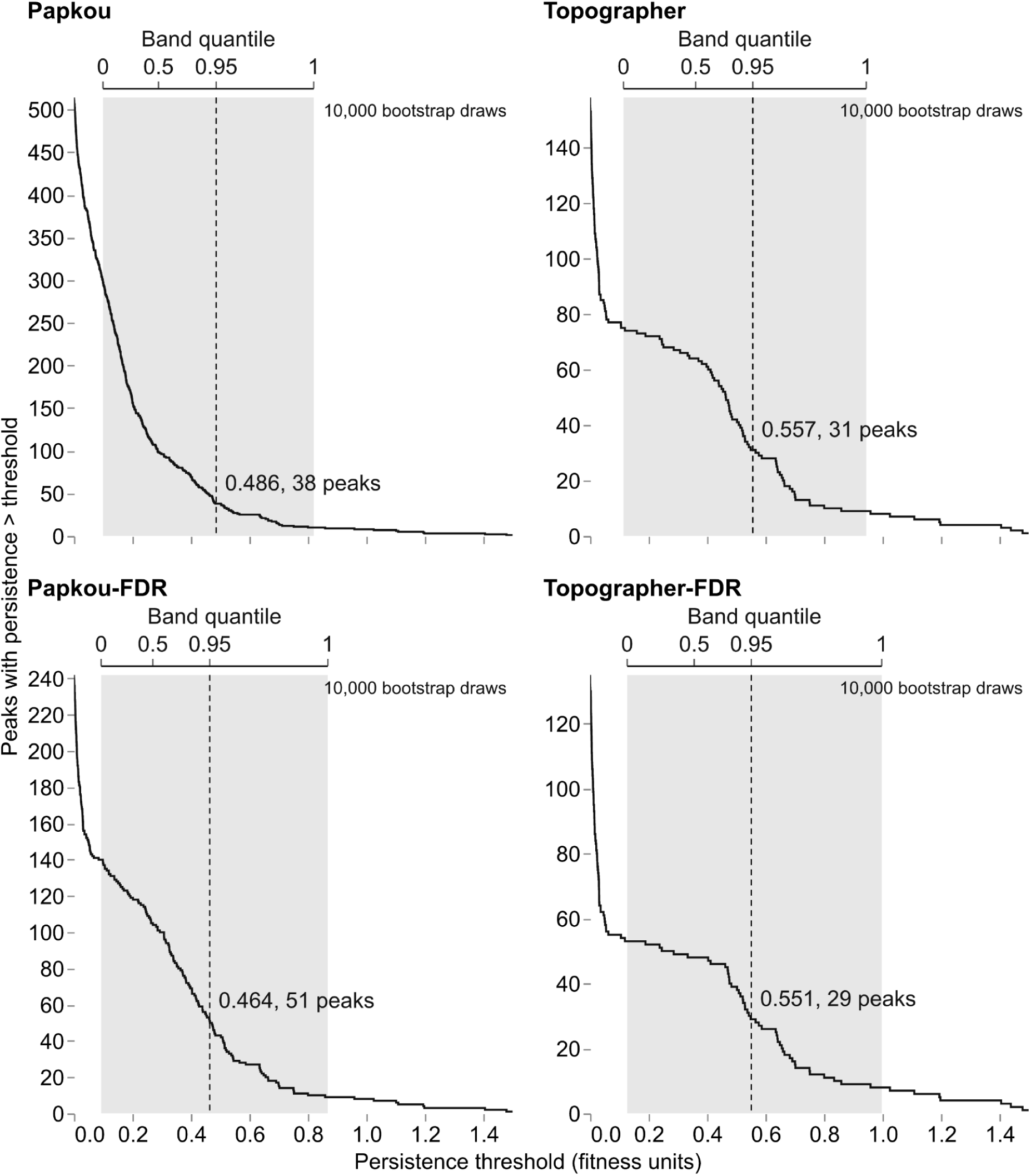
Peaks surviving a persistence threshold. Number of nominal peaks with persistence strictly greater than a threshold τ (0 to 1.5 fitness units) for the Papkou graph (left) and the Topographer graph (right), without FDR control (top) and with BY q = 0.05 (bottom), from bootstraps of 10,000 draws (seed 20261019). Each panel marks the threshold at band quantile 0.95 and the number of peaks above it. The gray area shows the quantile span from 0 to 0.999.

**S6 Fig.**
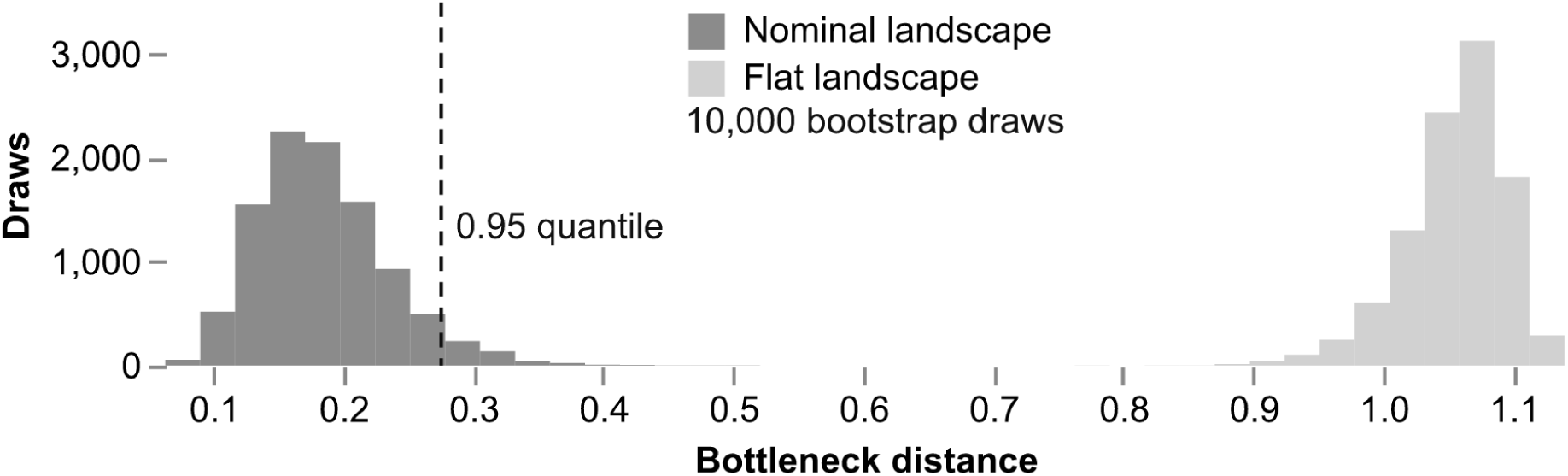
Bootstrap confidence band on the Topographer-FDR graph. Bootstrap confidence band on the Topographer graph. Bottleneck distances to the nominal diagram D₀ for the 10,000 nominal-landscape draws (seed 20261019) and for the flat-landscape draws (zero means, same σᵢ), with a dashed line at the confidence band radius c, the 0.95 quantile of the nominal-landscape distances. The flat draws are a sanity check and do not set c. Both sets of draws are compared with the nominal diagram D₀.

**S7 Fig.**
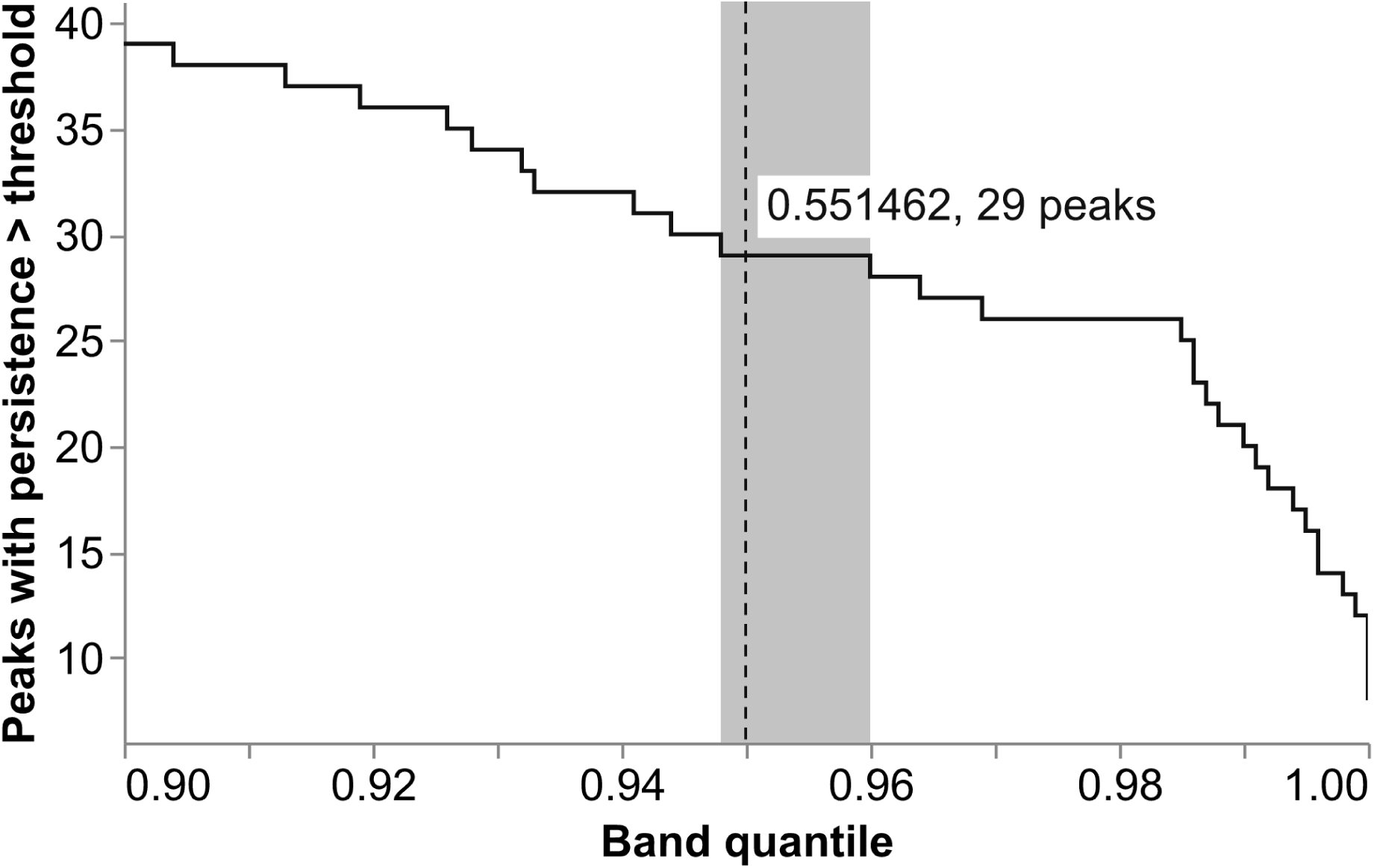
Band-quantile scan of the Topographer bootstrap. Number of Topographer-FDR graph peaks (BY q = 0.05)Number of Topographer graph peaks (BY q = 0.05) with persistence strictly greater than the bootstrapped threshold τ(q) = 2Q(q) against the band quantile q (0.90 to 1.00; grid step 0.001), for the 10,000-draw run with seed 20261019. The dashed line marks q = 0.95 and is labelled with its threshold and surviving count; the shaded interval is the range of q over which that count holds.

**S8 Fig.**
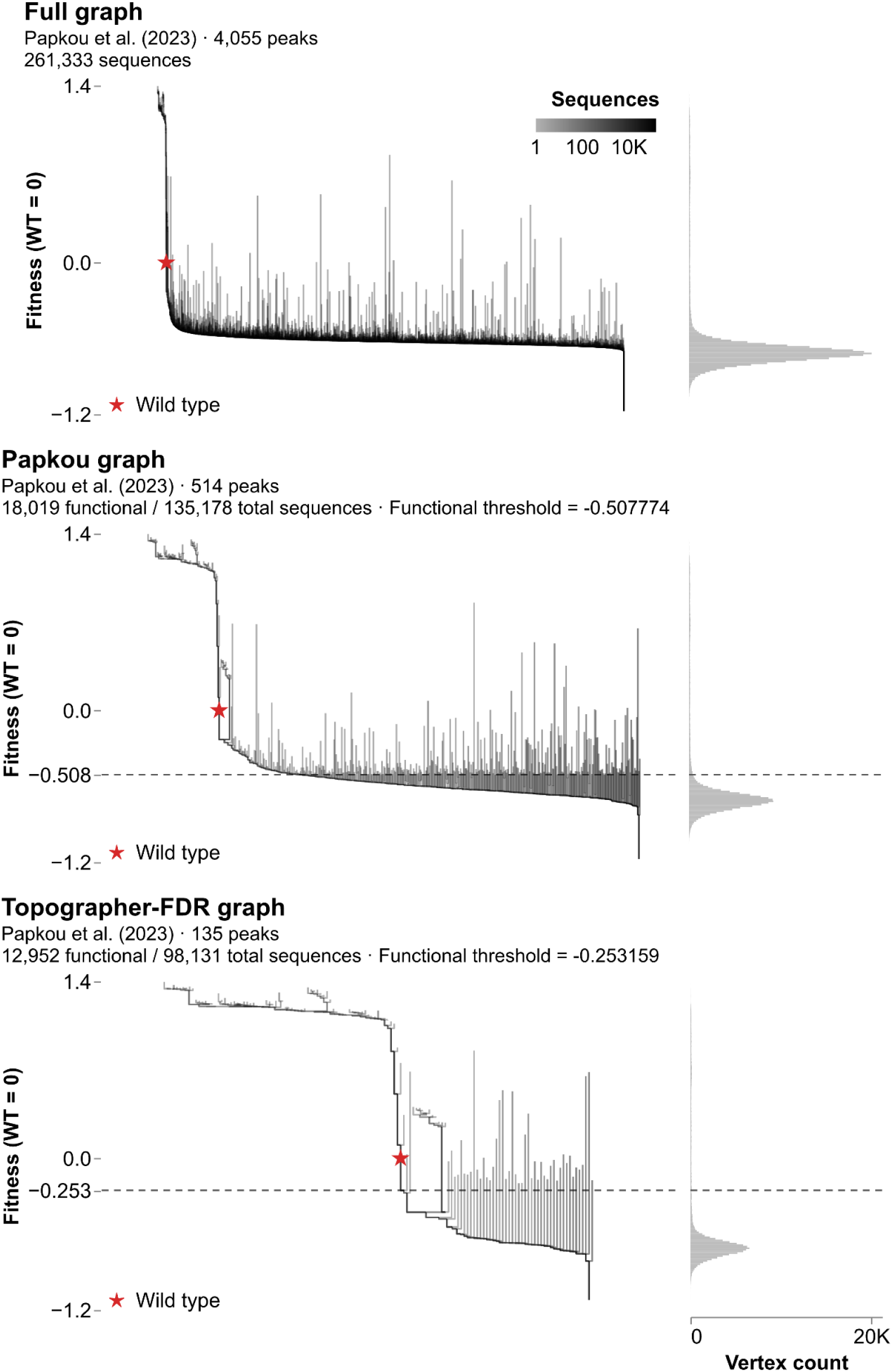
Split trees of the full, Papkou and Topographer graphs. Split trees computed independently for the Full graph, the Papkou graph (functional threshold −0.507774) and the Topographer-FDR graph (T = −0.253159, BY q = 0.05)and the Topographer graph (T = −0.253159, BY q = 0.05), each beside a 200-bin fitness histogram. The rows share the fitness axis, the histogram count scale and one logarithmic branch-vertex-count scale. Dashed lines mark each graph’s functional threshold across the tree and its histogram; the Full graph has no threshold. The red star marks the wild type.

**S9 Fig.**
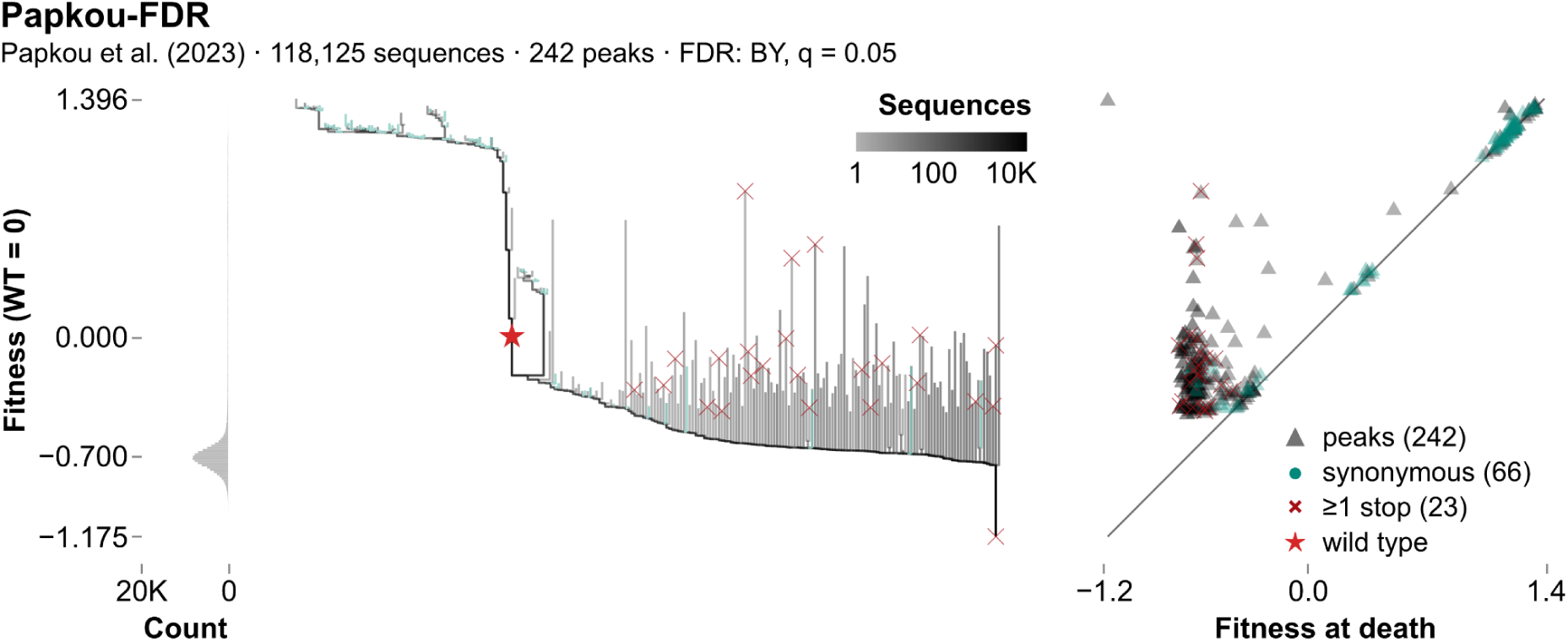
Split tree of the Papkou graph with BY q = 0.05. Split tree of the Papkou graph (118,125 sequences, 242 peaks) with functional genotypes called by BY at q = 0.05 at the published threshold (−0.507774), beside its persistence diagram of fitness at birth against fitness at death, with a histogram of the fitness of all genotypes above the diagram. Crosses mark peaks with at least one stop codon; synonymous leaves are green. The red star marks the wild type.

**S10 Fig.**
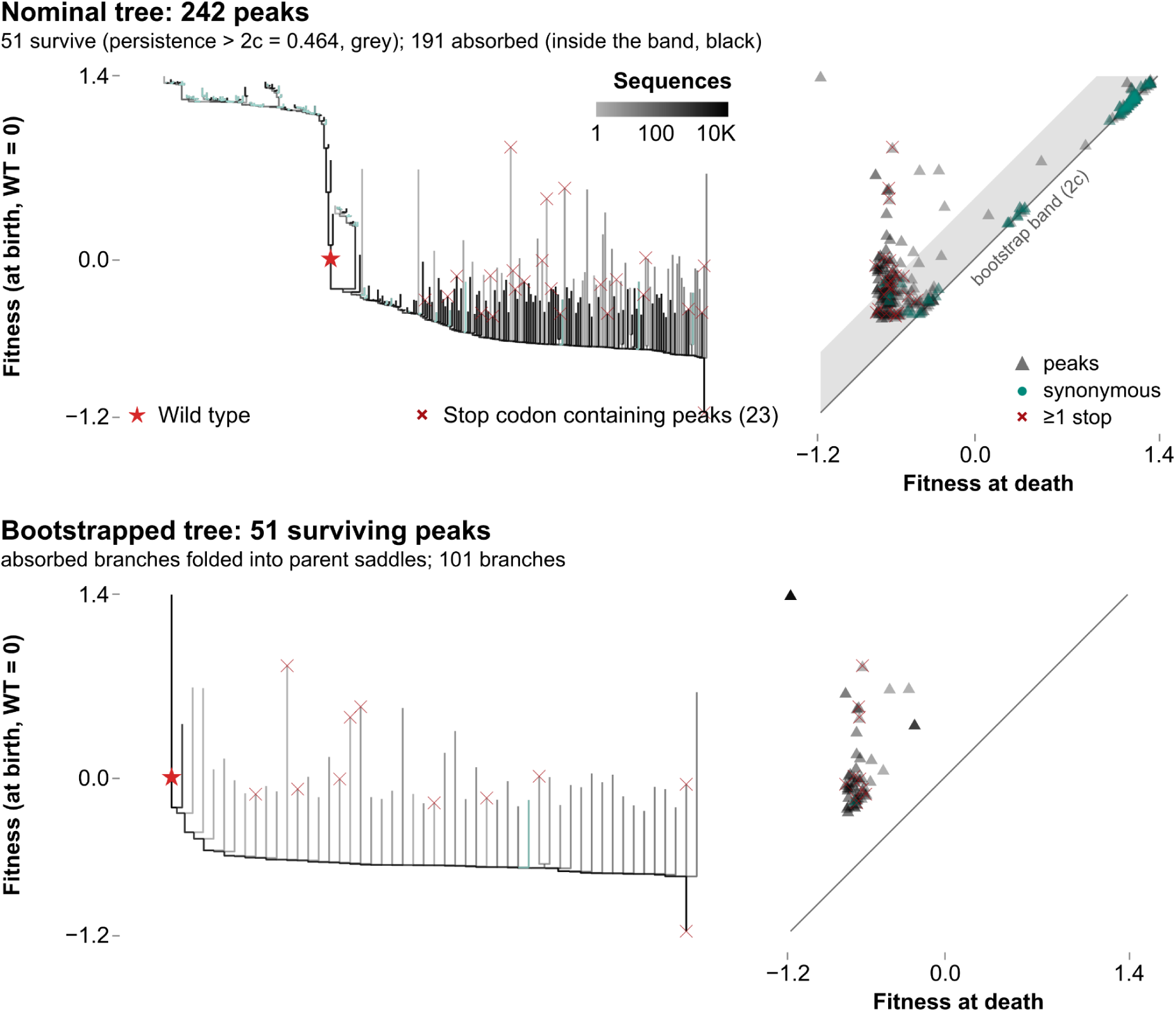
Bootstrap-band simplification of the Papkou tree. Split tree of the Papkou graph (BY q = 0.05 at the published threshold −0.507774) before (top) and after (bottom) bootstrap-band simplification (B = 10,000 draws; seed 20261019; band quantile 0.95), each beside its persistence diagram. Crosses mark peaks with at least one stop codon, synonymous leaves are green, and absorbed leaf branches are black.

**S11 Fig.**
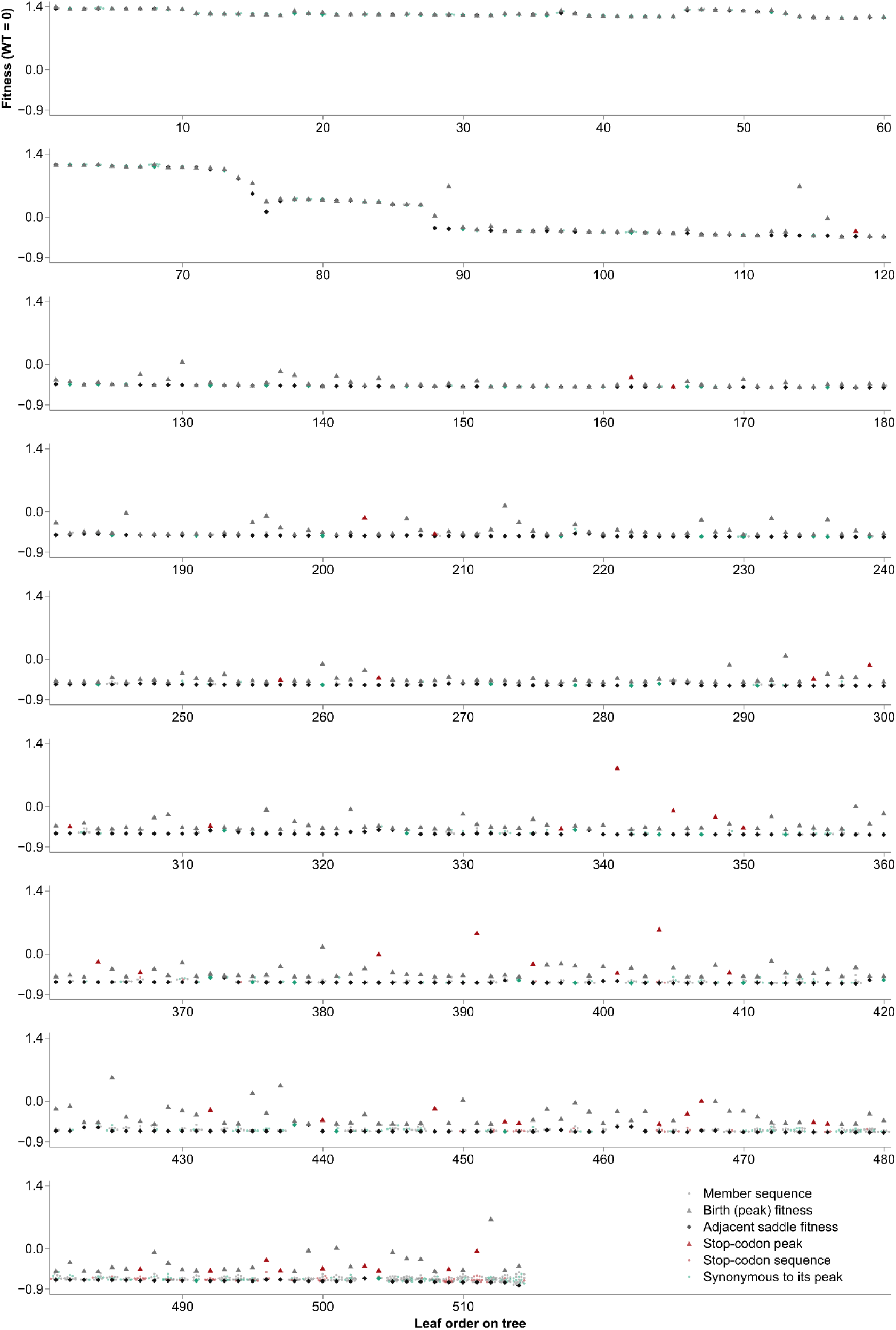
Leaf swarm of the Papkou graph. 514 leaves/peaks of the nominal split tree of the Papkou graph, ordered by their left-to-right position on the tree. Each dot is one genotype of the leaf’s hill, the peak included, at its fitness; stop-codon genotypes are crimson and genotypes synonymous to the peak are green. On each column a solid line marks the leaf’s birth fitness and a dashed line the fitness of its adjacent saddle.

**S12 Fig.**
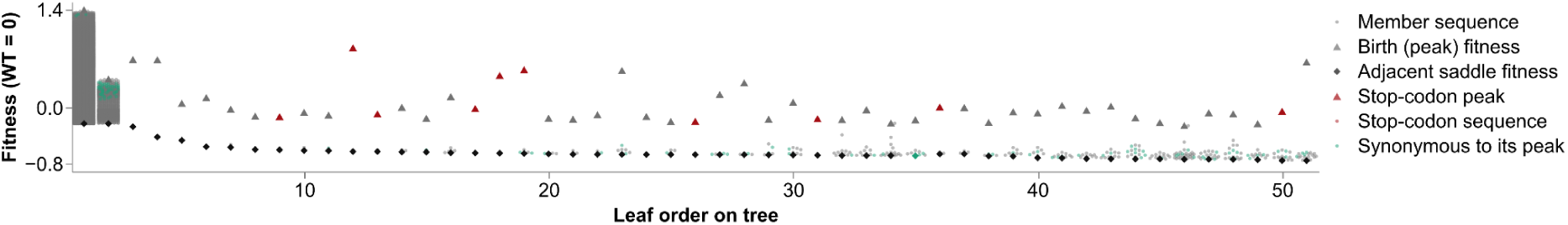
Leaf swarm of the bootstrap-band simplified Papkou tree (BY q = 0.05 at the published threshold; B = 10,000 draws; seed 20261019; band quantile 0.95). 51 leaves/peaks, ordered by their left-to-right position on the tree. Each dot is one genotype of the leaf’s hill, the peak included, at its fitness; stop-codon genotypes are crimson and genotypes synonymous to the peak are green. On each column a solid line marks the leaf’s birth fitness and a dashed line the fitness of its adjacent saddle.

**S13 Fig.**
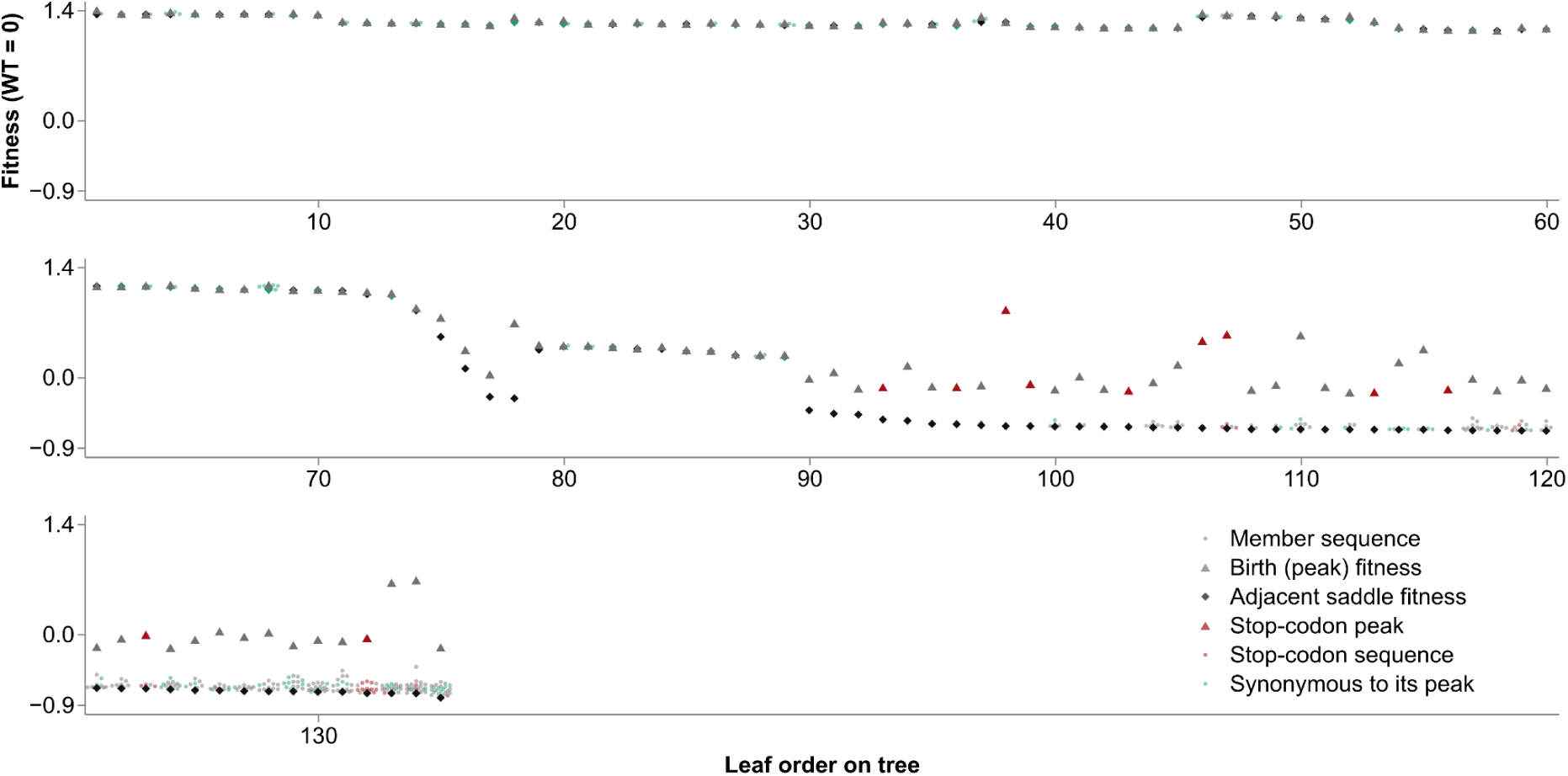
Leaf swarm of the Topographer-FDR graph. As S11 Fig, for the nominal split tree of the Topographer-FDR graph (BY q = 0.05)Leaf swarm of the Topographer graph. As S11 Fig, for the nominal split tree of the Topographer graph (BY q = 0.05) with 135 leaves/peaks.

**S14 Fig.**
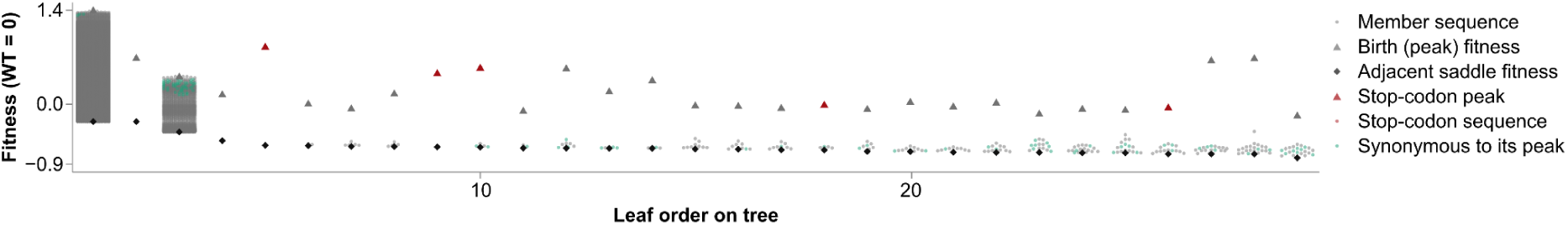
Leaf swarm of the bootstrap-band simplified Topographer tree. As S11 Fig, for the Topographer-FDR graph (BY q = 0.05) after bootstrap-band for the Topographer graph (BY q = 0.05) after bootstrap-band simplification (B = 10,000 draws; seed 20261019; band quantile 0.95; 29 surviving peaks).

**S15 Fig.**
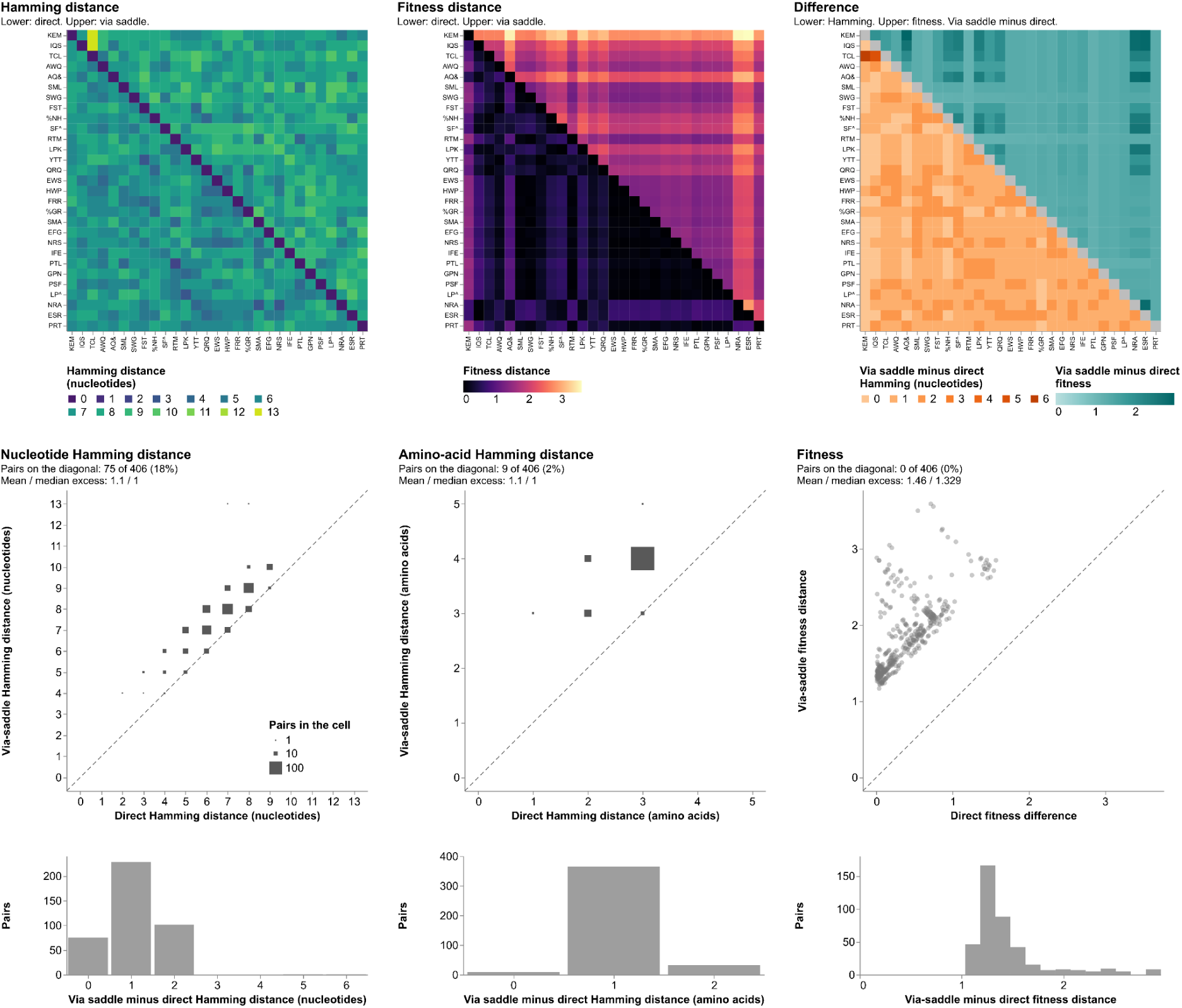
Peak-to-peak genetic and fitness distance on the Topographer-FDR bootstrapped tree. Distances among all 406 unordered pairs of the 29 peaks retained after bootstrap-band simplification of the Topographer-FDR graph (**Fig 8B**; **Table 2**). Three rows of three panels. **Top**: square heat maps in the tree’s left-to-right leaf order (amino-acid tick labels; stop codons as %, ^ and &). Lower triangle, direct distance; upper triangle, distance via the pair’s common saddle; diagonal 0. **Left**, nucleotide Hamming (viridis); **centre**, fitness (magma); **right**, via-saddle minus direct (Hamming, oranges, below the diagonal; fitness, teals, above). **Middle**: direct (x) against via-saddle (y) distance, with a dashed y = x line. Hamming panels show a dark-grey square per occupied integer cell, area linear in the pair count (legend 1, 10 and 100); and direct vs via-saddle peak fitness pairs scatter. **Bottom**: histograms of via-saddle minus direct for the same three quantities (integer bars for Hamming; grey). All distances use raw fitness.

**S16 Fig.**
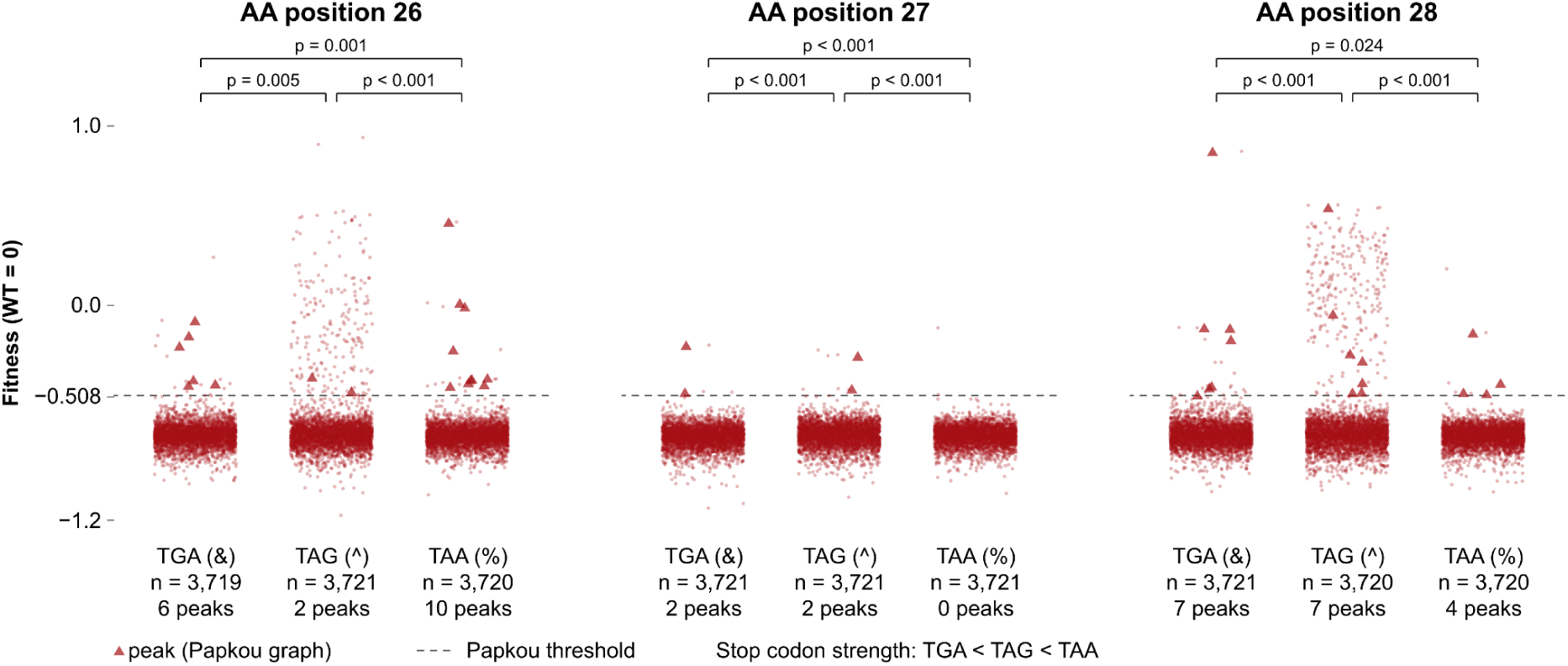
Single stop codon fitness distribution across amino-acid sites. Sequences with exactly one stop codon, shown as a jittered crimson strip in three panels (amino-acid positions 26, 27 and 28). Within each panel the stop codons run TGA (&), TAG (^) and TAA (%) from left to right. Axis labels give the per-group sample size and the number of Papkou-graph peaks (published threshold, no FDR) among that group. A dashed line marks the Papkou threshold (−0.507774). Brackets show two-sided Mann–Whitney U p-values between stop codons within each position, Holm-adjusted across the nine comparisons. In total the figure shows 33,484 single-stop sequences and 40 such peaks (TGA 15, TAG 11, TAA 14).

**S17 Fig.**
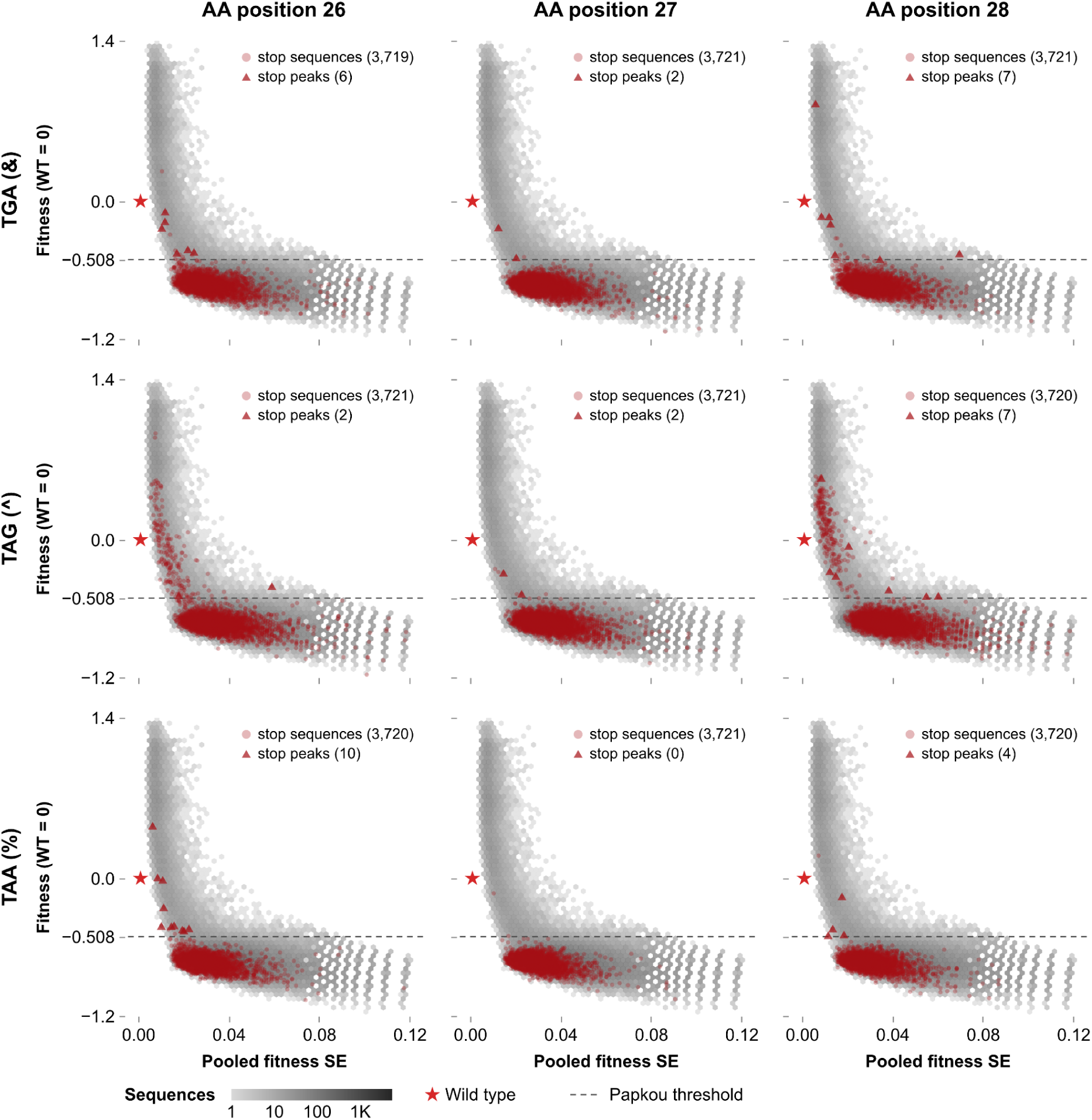
Single stop codon fitness distribution across amino-acid sites as in S16 Fig, overlaid on the fitness-vs-SE map for all sequences. A 3 × 3 grid with rows TGA (&), TAG (^) and TAA (%) and columns amino-acid positions 26, 27 and 28, using the same single-stop sequences and Papkou-graph peaks as **S16 Fig**. Each panel plots pooled fitness SE against fitness (WT = 0) on the same axes as Fig 6. A red star marks the wild type; a dashed line marks the Papkou threshold (−0.507774). The legend under the grid carries the density colour bar, the wild-type star and the threshold.

## References

1. Wittmann BJ, Yue Y, Arnold FH. Informed training set design enables efficient machine learning-assisted directed protein evolution. Cell Syst. 2021;12: 1026–1045.e7.

2. Freschlin CR, Fahlberg SA, Heinzelman P, Romero PA. Neural network extrapolation to distant regions of the protein fitness landscape. Nat Commun. 2024;15: 6405.

3. Wu Z, Kan SBJ, Lewis RD, Wittmann BJ, Arnold FH. Machine learning-assisted directed protein evolution with combinatorial libraries. Proc Natl Acad Sci U S A. 2019;116: 8852–8858.

4. Sun H, He L, Deng P, Liu G, Zhao Z, Jiang Y, et al. Accelerating protein engineering with fitness landscape modelling and reinforcement learning. Nat Mach Intell. 2025;7: 1446–1460.

5. Song C, Ma L, Xue L, Xu Y, Zhang Q, Liu Y, et al. Navigating high-order protein fitness landscapes via deep learning on directed evolution trajectories. Proc Natl Acad Sci U S A. 2026;123: e2520561123.

6. Ma Z, Li W, Shen Y, Xu Y, Liu G, Chang J, et al. EvoAI enables extreme compression and reconstruction of the protein sequence space. Nat Methods. 2025;22: 102–112.

7. Jiang F, Kang L, Li M, Zhong B, Chen X, Wu B, et al. Deep learning-guided dual-fitness evolution of T7 RNA polymerase for enhanced stability and activity. Nucleic Acids Res. 2026;54: gkag259.

8. Kaushik R, Piroozmand F, Re S. Computational navigation of constrained multidimensional protein fitness landscapes. FEBS Lett. 2026. doi:10.1002/1873-3468.70442

9. Greenbury SF, Louis AA, Ahnert SE. The structure of genotype-phenotype maps makes fitness landscapes navigable. Nat Ecol Evol. 2022;6: 1742–1752.

10. Bank C. Epistasis and adaptation on fitness landscapes. Annu Rev Ecol Evol Syst. 2022;53. doi:10.1146/annurev-ecolsys-102320-112153

11. Fragata I, Blanckaert A, Dias Louro MA, Liberles DA, Bank C. Evolution in the light of fitness landscape theory. Trends Ecol Evol. 2019;34: 69–82.

12. de Visser JAGM, Krug J. Empirical fitness landscapes and the predictability of evolution. Nat Rev Genet. 2014;15: 480–490.

13. Kemble H, Nghe P, Tenaillon O. Recent insights into the genotype-phenotype relationship from massively parallel genetic assays. Evol Appl. 2019;12: 1721–1742.

14. Srivastava M, Bank C, Krug J, Das SG. Evolution as fitness landscape navigation: Concepts, Measures, and Emerging Questions. arXiv [q-bio.PE]. 2026. doi:10.48550/arXiv.2604.17036

15. Wright S. The roles of mutation, inbreeding, crossbreeding and selection in evolution. Proc Sixth Int Congr Genet. 1932;1: 356–366.

16. Sarkisyan KS, Bolotin DA, Meer MV, Usmanova DR, Mishin AS, Sharonov GV, et al. Local fitness landscape of the green fluorescent protein. Nature. 2016;533: 397–401.

17. Pokusaeva VO, Usmanova DR, Putintseva EV, Espinar L, Sarkisyan KS, Mishin AS, et al. An experimental assay of the interactions of amino acids from orthologous sequences shaping a complex fitness landscape. PLoS Genet. 2019;15: e1008079.

18. Tamer YT, Gaszek IK, Abdizadeh H, Batur TA, Reynolds KA, Atilgan AR, et al. High-Order Epistasis in Catalytic Power of Dihydrofolate Reductase Gives Rise to a Rugged Fitness Landscape in the Presence of Trimethoprim Selection. Mol Biol Evol. 2019;36: 1533–1550.

19. Wu NC, Dai L, Olson CA, Lloyd-Smith JO, Sun R. Adaptation in protein fitness landscapes is facilitated by indirect paths. Elife. 2016;5: e16965.

20. Canale AS, Cote-Hammarlof PA, Flynn JM, Bolon DN. Evolutionary mechanisms studied through protein fitness landscapes. Curr Opin Struct Biol. 2018;48: 141–148.

21. Kondrashov DA, Kondrashov FA. Topological features of rugged fitness landscapes in sequence space. Trends Genet. 2015;31: 24–33.

22. McCandlish DM. Visualizing fitness landscapes. Evolution. 2011;65: 1544–1558.

23. Martí-Gómez C, Zhou J, Chen W-C, Stoltzfus A, Kinney JB, McCandlish DM. Inference and visualization of complex genotype-phenotype maps. Mol Biol Evol. 2026;43: msag023.

24. Kell DB, Roberts I. How far can you go? Extrapolating values of catalytic activity from known protein landscapes in natural and directed evolution. Chem Soc Rev. 2026;55: 6417–6452.

25. Gavrilets S. Evolution and speciation on holey adaptive landscapes. Trends Ecol Evol. 1997;12: 307–312.

26. Agarwala A, Fisher DS. Adaptive walks on high-dimensional fitness landscapes and seascapes with distance-dependent statistics. Theor Popul Biol. 2019;130: 13–49.

27. Povolotskaya IS, Kondrashov FA. Sequence space and the ongoing expansion of the protein universe. Nature. 2010;465: 922–926.

28. Szendro IG, Schenk MF, Franke J, Krug J, de Visser JAGM. Quantitative analyses of empirical fitness landscapes. J Stat Mech. 2013;2013: P01005.

29. Aita T, Uchiyama H, Inaoka T, Nakajima M, Kokubo T, Husimi Y. Analysis of a local fitness landscape with a model of the rough Mt. Fuji-type landscape: Application to prolyl endopeptidase and thermolysin. Biopolymers. 2000;54: 64–79.

30. Blanquart F, Bataillon T. Epistasis and the structure of fitness landscapes: Are experimental fitness landscapes compatible with Fisher’s geometric model? Genetics. 2016;203: 847–862.

31. Sandhu M, Mater AC, Matthews DS, Spence MA, Lenskiy AA, Jackson C. Investigating the determinants of performance in machine learning for protein fitness prediction. Protein Sci. 2025;34: e70235.

32. Van Cleve J, Weissman DB. Measuring ruggedness in fitness landscapes. Proc Natl Acad Sci U S A. 2015;112: 7345–7346.

33. Nahum JR, Godfrey-Smith P, Harding BN, Marcus JH, Carlson-Stevermer J, Kerr B. A tortoise-hare pattern seen in adapting structured and unstructured populations suggests a rugged fitness landscape in bacteria. Proc Natl Acad Sci U S A. 2015;112: 7530–7535.

34. Hayashi Y, Aita T, Toyota H, Husimi Y, Urabe I, Yomo T. Experimental rugged fitness landscape in protein sequence space. PLoS One. 2006;1: e96.

35. Meger AT, Spence MA, Sandhu M, Matthews D, Chen J, Jackson CJ, et al. Rugged fitness landscapes minimize promiscuity in the evolution of transcriptional repressors. Cell Syst. 2024;15: 374–387.e6.

36. Papkou A, Garcia-Pastor L, Escudero JA, Wagner A. A rugged yet easily navigable fitness landscape. Science. 2023;382: eadh3860.

37. Westmann CA, Goldbach L, Wagner A. The adaptive landscapes of three global Escherichia coli transcriptional regulators. Elife. 2026;14: RP103774.

38. Thyagarajan B, Bloom JD. The inherent mutational tolerance and antigenic evolvability of influenza hemagglutinin. Elife. 2014;3. doi:10.7554/eLife.03300

39. Bershtein S, Segal M, Bekerman R, Tokuriki N, Tawfik DS. Robustness-epistasis link shapes the fitness landscape of a randomly drifting protein. Nature. 2006;444: 929–932.

40. Haddox HK, Dingens AS, Hilton SK, Overbaugh J, Bloom JD. Mapping mutational effects along the evolutionary landscape of HIV envelope. Elife. 2018;7. doi:10.7554/eLife.34420

41. Tufts DM, Natarajan C, Revsbech IG, Projecto-Garcia J, Hoffmann FG, Weber RE, et al. Epistasis constrains mutational pathways of hemoglobin adaptation in high-altitude pikas. Mol Biol Evol. 2015;32: 287–298.

42. Franke J, Klözer A, de Visser JAGM, Krug J. Evolutionary accessibility of mutational pathways. PLoS Comput Biol. 2011;7: e1002134.

43. Kryazhimskiy S, Rice DP, Jerison ER, Desai MM. Microbial evolution. Global epistasis makes adaptation predictable despite sequence-level stochasticity. Science. 2014;344: 1519–1522.

44. Ogbunugafor CB, Eppstein MJ. Competition along trajectories governs adaptation rates towards antimicrobial resistance. Nat Ecol Evol. 2016;1: 7.

45. Weinreich DM, Delaney NF, Depristo MA, Hartl DL. Darwinian evolution can follow only very few mutational paths to fitter proteins. Science. 2006;312: 111–114.

46. Domingo J, Diss G, Lehner B. Pairwise and higher-order genetic interactions during the evolution of a tRNA. Nature. 2018;558: 117–121.

47. Bendixsen DP, Østman B, Hayden EJ. Negative epistasis in experimental RNA fitness landscapes. J Mol Evol. 2017;85: 159–168.

48. Sailer ZR, Harms MJ. High-order epistasis shapes evolutionary trajectories. PLoS Comput Biol. 2017;13: e1005541.

49. Gaszek IK, Yildiz MS, Meng Z, de la Paz JA, Alvarez SM, Sezer D, et al. Higher-order epistasis drives evolutionary unpredictability toward new antibiotic resistance. Nat Commun. 2026; 1–18.

50. Birgy A, Roussel C, Kemble H, Mullaert J, Panigoni K, Chapron A, et al. Origins and breadth of pairwise epistasis in an α-helix of β-lactamase TEM-1. Nat Commun. 2026;17: 4083.

51. Huynh N, Kazan IC, Lu J, Kolbaba-Kartchner B, Mills JH, Ozkan SB. A protein dynamics-based deep learning model enhances predictions of fitness and epistasis. Proc Natl Acad Sci U S A. 2025;122: e2502444122.

52. Gong LI, Suchard MA, Bloom JD. Stability-mediated epistasis constrains the evolution of an influenza protein. Elife. 2013;2: e00631.

53. Adams RM, Kinney JB, Walczak AM, Mora T. Epistasis in a fitness landscape defined by antibody-antigen binding free energy. Cell Syst. 2019;8: 86–93.e3.

54. Starr TN, Greaney AJ, Hilton SK, Ellis D, Crawford KHD, Dingens AS, et al. Deep mutational scanning of SARS-CoV-2 receptor binding domain reveals constraints on folding and ACE2 binding. Cell. 2020;182: 1295–1310.e20.

55. Phillips AM, Lawrence KR, Moulana A, Dupic T, Chang J, Johnson MS, et al. Binding affinity landscapes constrain the evolution of broadly neutralizing anti-influenza antibodies. Elife. 2021;10: e71393.

56. Storz JF. Compensatory mutations and epistasis for protein function. Curr Opin Struct Biol. 2018;50: 18–25.

57. Kondrashov AS, Sunyaev S, Kondrashov FA. Dobzhansky-Muller incompatibilities in protein evolution. Proc Natl Acad Sci U S A. 2002;99: 14878–14883.

58. DePristo MA, Weinreich DM, Hartl DL. Missense meanderings in sequence space: a biophysical view of protein evolution. Nat Rev Genet. 2005;6: 678–687.

59. Carr H, Snoeyink J, Axen U. Computing contour trees in all dimensions. Comput Geom. 2003;24: 75–94.

60. Flamm C, Fontana W, Hofacker IL, Schuster P. RNA folding at elementary step resolution. RNA. 2000;6: 325–338.

61. Becker OM, Karplus M. The topology of multidimensional potential energy surfaces: Theory and application to peptide structure and kinetics. J Chem Phys. 1997;106: 1495–1517.

62. Wales DJ, Miller MA, Walsh TR. Archetypal energy landscapes. Nature. 1998;394: 758–760.

63. Flamm C, Hofacker IL, Stadler PF, Wolfinger MT. Barrier trees of degenerate landscapes. Z Phys Chem (N F). 2002;216. doi:10.1524/zpch.2002.216.2.155

64. Edelsbrunner H, Harer JL. Computational Topology. Providence, RI: American Mathematical Society; 2010.

65. Edelsbrunner, Letscher, Zomorodian. Topological persistence and simplification. Discrete Comput Geom. 2002;28: 511–533.

66. Cohen-Steiner D, Edelsbrunner H, Harer J. Extending persistence using Poincaré and lefschetz duality. Found Comut Math. 2009;9: 79–103.

67. Edelsbrunner H, Harer JL. Computational Topology: An Introduction. Providence, RI: American Mathematical Society; 2010.

68. Horton RE. Erosional development of streams and their drainage basins; Hydrophysical approach to quantitative morphology. Geol Soc Am Bull. 1945;56: 275.

69. Strahler AN. Quantitative analysis of watershed geomorphology. Transactions. 1957;38: 913.

70. Yan L, Wang Y, Munch E, Gasparovic E, Wang B. A structural average of labeled merge trees for uncertainty visualization. IEEE Trans Vis Comput Graph. 2020;26: 832–842.

71. Cohen-Steiner D, Edelsbrunner H, Harer J. Stability of persistence diagrams. Discrete Comput Geom. 2007;37: 103–120.

72. Fasy BT, Lecci F, Rinaldo A, Wasserman L, Balakrishnan S, Singh A. Confidence sets for persistence diagrams. Ann Stat. 2014;42: 2301–2339.

73. Razo-Mejia M, Mani M, Petrov D. Bayesian inference of relative fitness on high-throughput pooled competition assays. PLoS Comput Biol. 2024;20: e1011937.

74. Nemoto T, Ocari T, Planul A, Tekinsoy M, Zin EA, Dalkara D, et al. ACIDES: on-line monitoring of forward genetic screens for protein engineering. Nat Commun. 2023;14: 8504.

75. Sezer D, Toprak E. Counting-based inference of mutant growth rates from pooled sequencing across growth regimes. bioRxivorg. bioRxiv; 2026. doi:10.1101/2025.10.10.681719

76. Levy SF, Blundell JR, Venkataram S, Petrov DA, Fisher DS, Sherlock G. Quantitative evolutionary dynamics using high-resolution lineage tracking. Nature. 2015;519: 181–186.

77. Rao Y, Sokirniy I, O’Brien E, Pritchard J. Synonymous mutations in essential genes infrequently produce fitness effects in human cell lines. Nucleic Acids Res. 2026;54: gkag733.

78. Kruglyak L, Beyer A, Bloom JS, Grossbach J, Lieberman TD, Mancuso CP, et al. Insufficient evidence for non-neutrality of synonymous mutations. Nature. 2023;616: E8–E9.

79. Johnston KE, Almhjell PJ, Watkins-Dulaney EJ, Liu G, Porter NJ, Yang J, et al. A combinatorially complete epistatic fitness landscape in an enzyme active site. Proc Natl Acad Sci U S A. 2024;121: e2400439121.

80. Lebeuf-Taylor E, McCloskey N, Bailey SF, Hinz A, Kassen R. The distribution of fitness effects among synonymous mutations in a gene under directional selection. Elife. 2019;8: e45952.

81. Carlsson G. Topology and data. Bull New Ser Am Math Soc. 2009;46: 255–308.

82. Nelder JA, Wedderburn RWM. Generalized Linear Models. J R Stat Soc Ser A. 1972;135: 370.

83. Rubin AF, Gelman H, Lucas N, Bajjalieh SM, Papenfuss AT, Speed TP, et al. A statistical framework for analyzing deep mutational scanning data. Genome Biol. 2017;18: 150.

84. Benjamini Y, Yekutieli D. The control of the false discovery rate in multiple testing under dependency. Ann Stat. 2001;29: 1165–1188.

85. Hamming RW. Error detecting and error correcting codes. Bell Syst Tech J. 1950;29: 147–160.

86. Shannon CE. A mathematical theory of communication. Bell Syst Tech J. 1948;27: 379–423.

87. Efron B. Bootstrap methods: Another look at the jackknife. Ann Stat. 1979;7: 1–26.

88. Papkou A. Code to reproduce data analyses and figures for manuscript “A rugged yet highly navigable landscape.” Zenodo; 2024. doi:10.5281/ZENODO.13837982

89. Benjamini Y, Hochberg Y. Controlling the false discovery rate: A practical and powerful approach to multiple testing. J R Stat Soc Series B Stat Methodol. 1995;57: 289–300.

90. Treinish M, Carvalho I, Tsilimigkounakis G, Sá N. rustworkx: A High-Performance Graph Library for Python. J Open Source Softw. 2022;7: 3968.

91. Zanini F. A universal tool for visualisation of networks and trees in Python. F1000Res. 2025;14: 1377.

